# Teaching reproducibility: a UK-wide comparison of undergraduate teaching in quantitative study design and analysis across four life science disciplines

**DOI:** 10.64898/2026.11.30.770142

**Authors:** Franziska McManus, Vanessa Armstrong, Kasia Banas, Kait Clark, Nick Colegrave, Hannah Cornish, Katie A. Gilligan-Lee, William P. Kay, Zografo Gina Koutsopoulou, Charlotte R. Pennington, Melanie I. Stefan, Jenny Terry, Nicola Romanò, Crispin Y. Jordan

## Abstract

Evidence indicates that much research in the life sciences is not reproducible, with important ethical consequences. While training likely impacts research practice, little work has assessed whether training includes content that provides skills that promote reproducible research. We characterized undergraduate training in quantitative study design and data analysis for four life science disciplines across the UK: Biology, Biomedical Science, Medicine, and Psychology. We contacted every appropriate department for these disciplines across the UK to survey teaching practice and obtained response rates ranging from 22% (Biomedical Science) to 38% (Medicine) across disciplines (103 department replies, total). Our survey addressed both ‘how’ teaching occurs (e.g., credits (time) devoted to topics) and ‘what’ content is taught (e.g., which statistical concepts and tests are covered). Our results reveal considerable variation both within and among disciplines with respect to ‘how’ and ‘what’ teaching occurs. For example, the number of credits devoted to teaching study design and analysis, and type of software employed (‘push-button’ vs. ‘scripting’), varies greatly, whereas some ‘core’ content (e.g., *t*-tests) is taught consistently across disciplines. Numerous topics associated with research reproducibility (e.g., power analysis; questionable research practices; open research) tend to be under-represented in the curriculum, but Psychology tends to be most likely to teach these topics. Our results provide a unique resource for universities to appraise their own teaching and opportunities for disciplines to learn from each other to improve training. We propose that teaching shift from emphasising statistical tests to developing skills for producing reproducible research.

## 1. INTRODUCTION

Trust and confidence in science and research findings hinges on being able to obtain consistent results when the same experiment or analysis is repeated with the same methodology (reproducibility) or with a different one (replicability; Nosek et al. 2025). Substantial evidence indicates, however, that much research across the life sciences does not fulfill these premises, suggesting the existence of a “reproducibility/replicability crisis” (for simplicity, we conflate both in the term “reproducibility” in this article). For example, several studies indicate that only between 11% - 46% of studies in Cancer Biology were reproducible in full (Prinz et al 2011; Begley & Ellis, 2012, Errington et al. 2021); similarly, less than 40% of studies were found to be reproducible in Psychology (Open Science Collaboration 2015). Moreover, while formal assessment of reproducibility in Ecology and Evolution has not yet been performed, discrepancies between “statistically significant” results and statistical power, as well as incomplete reporting, suggest undesirably low reproducibility here, too (Fidler et al. 2017). Reproducibility is a cornerstone of quantitative research (Pownall 2025), and low reproducibility presents serious ethical challenges, slows scientific progress, and casts doubt on scientific integrity (e.g., Freedman et al. 2015).

Numerous factors likely contribute to low reproducibility (Korbmacher et al. 2023), which include aspects of inadequate experimental design, inappropriate data analysis, and “questionable” research practices that bias reported outcomes. For example, low statistical power combined with publication bias (favouring statistically significant results) increases the risk of reporting false positive findings (Ioannidis 2005; Button et al. 2013; Parker et al 2016). Studies that lack randomization (e.g., Macleod et al 2008; Hirst et al 2014) and blinding (Hirst et al. 2014; Vesterinen et al 2010) have been shown to inflate effect sizes. Inappropriate statistical analyses also reduce reproducibility. For example, analyses of animal studies frequently fail to account for non-independent observations, effectively artificially inflating the sample size (e.g., Lazic et al 2018; Eleftheriou et al. 2025). In addition to technical problems with study design and analysis, researchers can frequently make decisions during data collection, analysis and publication that endanger reproducibility, so called “Questionable Research Practices”, e.g., p-hacking, or Hypothesizing After Results are Known (“HARKing”; Kerr 1998; John et al 2012; Fraser et al 2018; Nagy et al 2025).

Contributors to low reproducibility may exist for multiple reasons, ranging from unintentional poor practice, to deliberate scientific misconduct. In some cases, researchers will adopt poor practice to increase chances of publication and gain the associated rewards (John et al. 2012; Fraser et al 2018; Nguyen et al. 2023). In other cases, questionable behaviour might result from misconceptions about either statistical concepts or good research practice, (Motulsky 2015; Norris et al. 2022), which might be due, in part, to insufficient training, beginning at undergraduate level. However, few data exist that describe and compare training in study design and analysis across disciplines at undergraduate level to assess how it might impact research reproducibility across disciplines.

Multiple domain-specific studies have examined components of training in study design and analysis, focused on individual disciplines. Three decades ago, A’Brook and Weyers (1995) reported a survey of biological undergraduate training in statistics at UK universities, to determine what constitutes ‘core material’, document methods used to teach and who does the teaching, and at what year of study undergraduates learn these materials. More recently, several studies have characterized teaching of study design and analysis in Psychology (Freidrich et al. 2000, Freidrich et al, 2018; TARG Meta-Research Group 2022; see also Thibault et al. 2024) and Medicine and Dentistry (Farnell 2023). These studies support the view that insufficient training in study design and data analysis might be an important factor contributing to low reproducibility. However, while they shed light within their own disciplines, they do not provide cross-disciplinary insight into undergraduate training.

We characterized undergraduate training in study design and analysis across the Life Sciences by surveying teaching across UK universities for four disciplines: Psychology, Biology, Biomedical Science and Medicine. We focus on these four disciplines because, despite having varied research foci and employing different forms of measurements (data), they frequently adopt comparable experimental designs that call for similar analyses. By taking a multi-disciplinary approach, we seek to identify (1) universally under-taught topics related to reproducibility and (2) opportunities for disciplines to learn from one another to improve undergraduate training. Therefore, our study provides a cross-disciplinary resource to inform curriculum design to improve research reproducibility.

Our survey addresses two components of training in study design and analysis. First, we characterize factors that likely influence teaching effectiveness (i.e., ‘how’ teaching occurs), noting that assessing ‘teaching effectiveness’, per se, lies beyond our study. These include, for example, the amount of time allocated to teaching study design and analysis, how teaching is structured (stand-alone courses vs. integrated in multiple courses), whether teaching adopts a mathematical vs. “functional” perspective (defined below), and the software used (if any). Second, we characterize the content taught (i.e., ‘what’ teaching occurs) to identify underrepresented topics, with specific attention to topics related to research reproducibility: teaching of statistical concepts, study design, data handling, statistical tests, interpreting results, questionable research habits, open research, and ethics. Our results identify both ‘core’ topics commonly taught across the four disciplines and substantial variation within and between them. We also highlight topics linked to research reproducibility that remain underrepresented across curricula. We discuss these findings to inform approaches for improving reproducibility and developing students’ transferable research skills.

## 2. METHODS

### 2.1 Discipline definitions

For the purposes of our survey, we define the four disciplines as follows:

#### Psychology

Undergraduate degree in psychology accredited by the British Psychological Society (BPS) [https://portal.bps.org.uk/Accredited-Courses].

#### Biomedical Sciences

The study of biology with a long-term focus to improve human and animal health by improving understanding that benefits healthcare (e.g., Medical Science) or public health (e.g., Neuroscience, Reproductive Biology, Pharmacology, Infectious Diseases).

#### Biological Sciences

Biology, broadly defined, is the study of life. However, for the purposes of our survey, we distinguish “biology” from “biomedical sciences”. Hence, we restrict our definition of Biological Sciences to the study of biology without a long-term focus of improving human or animal health (e.g., Ecology, Evolution, Plant Sciences, Molecular Biology).

#### Medicine

a medical degree accredited by the General Medical Council. [https://www.gmc-uk.org/education/how-we-quality-assure-medical-education-and-training/evidence-data-and-intelligence/awarding-bodies-and-new-schools].

### 2.2 Aims and pre-registration

Our study is descriptive and exploratory in nature and therefore we do not test *a priori* hypotheses (with one exception; below). We address two aims using quantitative results: (1) characterize variation in teaching approaches within and among disciplines, for example, to identify differences among disciplines in the probability of teaching a given topic; (2) identify topics that are (not) taught universally across disciplines. Our survey also opportunistically collected qualitative data (i.e., open response questions) to collate information that may identify effective teaching practice; in this article we report the results from the quantitative data only. Pre-registration for this study can be found at: https://osf.io/prjku/overview

Our survey allowed respondents to indicate whether their replies applied to a sub-discipline within one of the four main disciplines (e.g., botany or zoology programs within Biology), to (i) allow comparison among sub-disciplines and (ii) ensure that our analyses considered independent student cohorts. However, only two respondents indicated a sub-discipline for their responses, which precluded a comparison among sub-disciplines that had been included as an *a priori* hypothesis in our pre-registration. Moreover, we used (at most) one completed survey per discipline per University, with one exception. The exception involved two survey submissions from different sub-disciplines of psychology (independent student cohorts), at one university. Therefore, each survey provides responses that apply to an independent student cohort in our analysis.

Based on anecdotal evidence from cross-disciplinary discussions with colleagues, we put forward one *a priori* hypothesis (indicated in our pre-registration), that the discipline of Psychology tends to devote more time (credits) on (a) quantitative study design and (b) data analysis than the remaining three disciplines.

We omitted two of the analyses proposed in the preregistration. We did not compare Scottish vs non-Scottish Universities due to restricted sample size; we did not use Fisher exact test in our analyses because we selected a Bayesian approach, instead.

### 2.3 General survey description and survey dates

The survey included both multiple-choice questions and open-response questions (available to view here: https://osf.io/prjku/overview). We used Qualtrics survey software (Provo, UT, 2023) to collect survey responses.

We obtained survey responses between 15 June and 1 November 2023.

### 2.4 Pilot survey

We tested an early version of the survey by sending it to colleagues to obtain early survey replies and comments, which yielded 9 completed responses. These responses highlighted a few minor issues. For example, we had not accounted for fact that Medicine has a longer degree when we initially asked about degree duration. We updated the survey in response to the feedback before circulating the survey more widely, and where possible, provided the initial respondents the opportunity to update their responses; the pre-registration was amended with these details.

### 2.5 Contacting Respondents

After piloting the study, we contacted potential respondents at universities that offered undergraduate programmes for our four disciplines. We created a list of universities that offer an undergraduate degree for each discipline, as per our definitions, above; the Supplemental Methods explain how we assembled this list. The full list can be found in the ‘data’ folder of our github site, https://github.com/f-mcmanus/ptas-survey-of-stats-teaching.

We used a multi-step process to contact participants. We began by contacting potential respondents recommended by members of the research team. As described in the pre-registration, we initially focussed on contacting medical schools (the discipline with fewest schools) to maximize the opportunity to sample all four disciplines. For the remainder of the study, we used a randomly ordered list of universities to contact departments, or we contacted staff members recommended by participants. We expect that any bias introduced by deviating from random order of sampling will be minimal because we contacted all eligible departments (disciplines) at all UK universities at least once. See Supplemental Methods for the protocols used to identify survey respondents at each university.

In some instances, we contacted multiple people for the same department; however, once a response was received for that department, any remaining Qualtrics survey links for that department were invalidated to avoid multiple responses per department. In one exception, a participant completed the survey and then recommended a colleague with more knowledge of the course; the first response was removed from the dataset.

### 2.6. Shared teaching between disciplines

In cases where respondents indicated that teaching was shared between disciplines (e.g. Biological and Biomedical Sciences), we attributed the responses to the primary discipline listed (see Results). This approach mitigated non-independence in the data, although it resulted in a small reduction in the effective sample size.

### 2.7 Stopping rule

Our pre-registration noted that we would *“complete sampling either when all disciplines (at all UK Universities) have been sampled, or when limited time and resources preclude further sampling. Within time constraints, all reasonable effort will be made to contact the relevant person/people at each university and for each discipline. For example, we will make a second attempt to contact people who have not responded to previous enquiries when we have not been able to contact anyone for that discipline at that university.”* Consistent with this rule, we managed to contact every eligible discipline per university across the UK at least once and followed this up with two rounds of reminder emails. We stopped collecting data once lack of resources (funding) precluded further effort, as indicated in the pre-registration.

### 2.8 Statistical Analyses

#### 2.8.1 Analysis overview

Our study primarily aimed to characterize teaching practices across disciplines (i.e., exploratory study). Therefore, we focussed on describing teaching practices (by calculating probabilities that they occur) and refrain from explicitly comparing practices among disciplines (e.g., via *p*-values). We employed a Bayesian framework in the R package, brms (Bürkner 2021; Version 2.21.0), running in R 4.3.3 (also see Supplementary Materials). We adopted a Bayesian framework, in part, because frequentist generalized linear models cannot produce meaningful error estimates for some of our data, where no variation occurred within a discipline (e.g., all responses within a discipline were ‘Yes’; the “extreme category problem”; Gelman et al. 2008). We assessed model convergence by examining Rhat (equal to 1) and model traces, ensured that coverage was greater than 1000 for each estimated parameter (Bürkner and Vuorre 2019), and assessed model fit via posterior predictive checks (using the function, brms::pp_check). We performed prior predictive checks to ensure the prior was only weakly informative and performed a prior sensitivity analysis using the method of Betancourt (2018). All models included ‘discipline’ as the independent variable, for which we set sum-to-zero contrasts (via ‘contr.sum’). We collected data on two aspects of teaching: ‘how’ teaching occurs and ‘what’ is taught. We modeled these data assuming multinomial and Bernoulli responses, respectively. All models employed logit link functions. We used weakly informative priors, which specified cauchy distributions with mean values of zero and standard deviations of 10 and 2.5 for Intercepts and other coefficients, respectively, as recommended by Gelman et al (2008), in particular to deal with the “extreme category problem”.

We present all results as probabilities (0–1) with median estimates and 95% credible intervals, calculated by the function, conditional_effects.

#### 2.8.2 Multinomial models: ‘How’ teaching occurs

Five survey questions assessed ‘how’ teaching of study design and analysis occurs, for which respondents selected one option from a list of ordered categories (i.e., ordinal data). We initially analysed these survey responses using cumulative ordinal models following methods of Bürkner and Vuorre (2019). However, results suggested the data may violate the assumption that predictors have the same effect on all response categories (model estimates poorly matched estimates from the raw data). We instead employed multinomial analyses of survey responses (via the ‘categorical’ family in brms with a logit link function). All multinomial models include ‘Discipline’ as the independent variable.

Model diagnostics indicated that all multinomial analyses converged well, had sufficient coverage (effective sample size) for estimated parameters, and performed well with respect to posterior predictive checks. Prior sensitivity analyses revealed that most multinomial analyses performed well, but some parameters associated with the extreme category problem were poorly identified, for which credible intervals should be interpreted cautiously (Credits for Study design (Medicine ‘60+ credits’); Credits for Data Analysis (Biomedical Science ‘40-59 credits’; Medicine ‘60+ credits’); Software Type (Medicine ‘Both’)).

#### 2.8.3 Bernoulli responses: ‘What’ is taught

Survey respondents were asked whether programmes provided instruction on a series of topics. In each case, respondents could select, ‘Yes’, “No”, or “Don’t know”. We judged that replies of “Don’t know” likely arise for multiple reasons and are therefore uninformative to understand teaching practice. Therefore, we removed ‘Don’t know’ replies from the dataset and focussed the analyses on estimating the probability that a programme taught a focal topic (‘Yes’) or not (‘No’). We modeled these data as Bernoulli responses. We indicate the total number of Yes/No responses in Figures to allow readers determine the number of “Don’t know” responses for each topic (equal to the difference between a discipline’s sample size and the total number of Yes/No replies). Except for four models (below), diagnostics indicated that models that assumed a Bernoulli response converged well, had sufficient coverage, and performed well for posterior predictive checks. Prior sensitivity analyses revealed no issues for 52 of the 70 ‘Bernoulli’ models; the remaining 18 models (as expected) were all associated with cases of extreme category problem for at least one discipline, and credible intervals should be interpreted cautiously (models listed in Supplementary Results). Four of these 18 cases initially exhibited low coverage, which we addressed by re-running the models with increased iterations.

### 2.8 Data and code availability

Pseudonymised data and code for analyses are available at https://github.com/f-mcmanus/ptas-survey-of-stats-teaching. We used Renv to provide a reproducible environment for others to be able to replicate our analyses.

## 3. RESULTS

### 3.1 Response rate and independence of responses

We contacted all 333 eligible UK life sciences departments and received 103 responses across 72 universities. We obtained a minimum response rate of 22% across disciplines: Biological Sciences (31/88; 35.2%); Biomedical Sciences (19/84; 22.6%); Medicine (15/39; 38.5%), and Psychology (38/123; 30.9%). Four Biological Sciences responses and four Biomedical Sciences responses were from departments sharing core teaching with the other discipline. Based on free-text responses to question 2b (see survey in pre-registration materials), we estimate that a further seven universities provide shared teaching across these disciplines. In three cases, the respondent selected Biological Sciences, and in four cases Biomedical Sciences. Overall, applying responses to a single discipline (Methods) minimally affected the sample distribution and is unlikely to bias our estimates.

### 3.2 ‘How’ teaching occurs (multinomial analyses)

Five questions characterized aspects of how teaching is delivered, described below.

#### 3.2.1 “How”: How many credits (time) devoted to study design?

We asked respondents, “How many credits of instruction in quantitative study design do students receive in core (compulsory) teaching across the entire undergraduate degree?” As a guide, we added, “1 credit = approximately 10 hours of study, including independent study. A course that runs for one semester is usually 20 credits (200 hours of study time). A full semester of teaching often consists of 60 credits.” These instructions to respondents follow UK credit guidelines and frequent practice in the United Kingdom. Respondents selected one of 10 options for number of credits: zero; 1-9; 10-19; … 70-79; 80+.

The number of credits allocated to teaching study design varied greatly, where respondents selected every credit category except for 70-79 (Table 1A). However, 13 out of the 40 combinations of ten credit categories and four disciplines remained unselected. Unselected categories can present challenges during analysis (“extreme category problem”). Therefore, for our analysis, we combined our original 10 response categories into four categories to reduce instances of unselected categories (from 13 to 1). The new credit categories include: 0-19; 20-39; 40-59; 60+. Respectively, these four groups roughly correspond to “less than one full semester” (typically < 10 weeks), “more than (or equal to) one semester but less than two semesters”; “more than (or equal to) two semesters but less than three semesters”; “three or more semesters”.

**Table 1:** Number of programmes in Biological Sciences (Bio), Biomedical Sciences (Biomed), Medicine (Med) and Psychology (Psych) that report allocating a given number of credits (columns) to teach study design (A) or data analysis (B).

| **A: Study design** |  |  |  |  |  |  |  |  |  |  |
|  | **Number of Credits** |  |  |  |  |  |  |  |  |  |
| **Discipline** | **0** | **1-9** | **10-19** | **20-29** | **30-39** | **40-49** | **50-59** | **60-69** | **70-79** | **80+** |
|---|---|---|---|---|---|---|---|---|---|---|
| **Bio** | 0 | 12 | 5 | 8 | 2 | 2 | 1 | 0 | 0 | 1 |
| **Biomed** | 3 | 7 | 4 | 3 | 0 | 1 | 0 | 0 | 0 | 1 |
| **Med** | 0 | 5 | 6 | 1 | 1 | 1 | 1 | 0 | 0 | 0 |
| **Psych** | 0 | 1 | 4 | 11 | 3 | 4 | 1 | 6 | 0 | 8 |
| **B: Data analysis** |  |  |  |  |  |  |  |  |  |  |
| **Bio** | 0 | 6 | 9 | 8 | 2 | 3 | 1 | 1 | 0 | 1 |
| **Biomed** | 0 | 2 | 10 | 5 | 0 | 0 | 0 | 0 | 0 | 2 |
| **Med** | 0 | 8 | 2 | 4 | 0 | 0 | 1 | 0 | 0 | 0 |
| **Psych** | 0 | 1 | 1 | 4 | 8 | 7 | 2 | 7 | 0 | 8 |

Overall, Biological Sciences, Biomedical Sciences and Medicine programmes tended to provide similar credits in study design, but Biological Sciences tended to offer the most credits among these three disciplines (Figure 1). More than half of programmes in these three disciplines offered less than one semester training (i.e., 0-19 credits) (median probability, 95% Credible Interval: Biology 0.55, 0.39-0.72, Biomed 0.73, 0.52 - 0.89, Medicine 0.72, 0.48 - 0.89). The slightly lower probability of Biology to provide 0-19 credits likely reflects an increased tendency to provide more than one semester (but less than two) of training (20-39 credits; Biology 0.31, 0.17-0.48), relative to Biomedical Sciences and Medicine, (20-39; Biomed 0.15, 0.04-0.35, Medicine 0.13, 0.02-0.34). The median probability of providing two or more semesters (40-59 or 60+ credits) was below 15% for all three disciplines (40-59, Biology 0.09, 0.02 – 0.22, Biomed 0.05, 0.003 – 0.20, Medicine 0.12, 0.02 – 0.33; 60+, Biology 0.02, 0.001 – 0.11, Biomed 0.04, 0.002 – 0.17, Medicine 0.003, 1*10^-7^ – 0.09).

**Figure 1:**
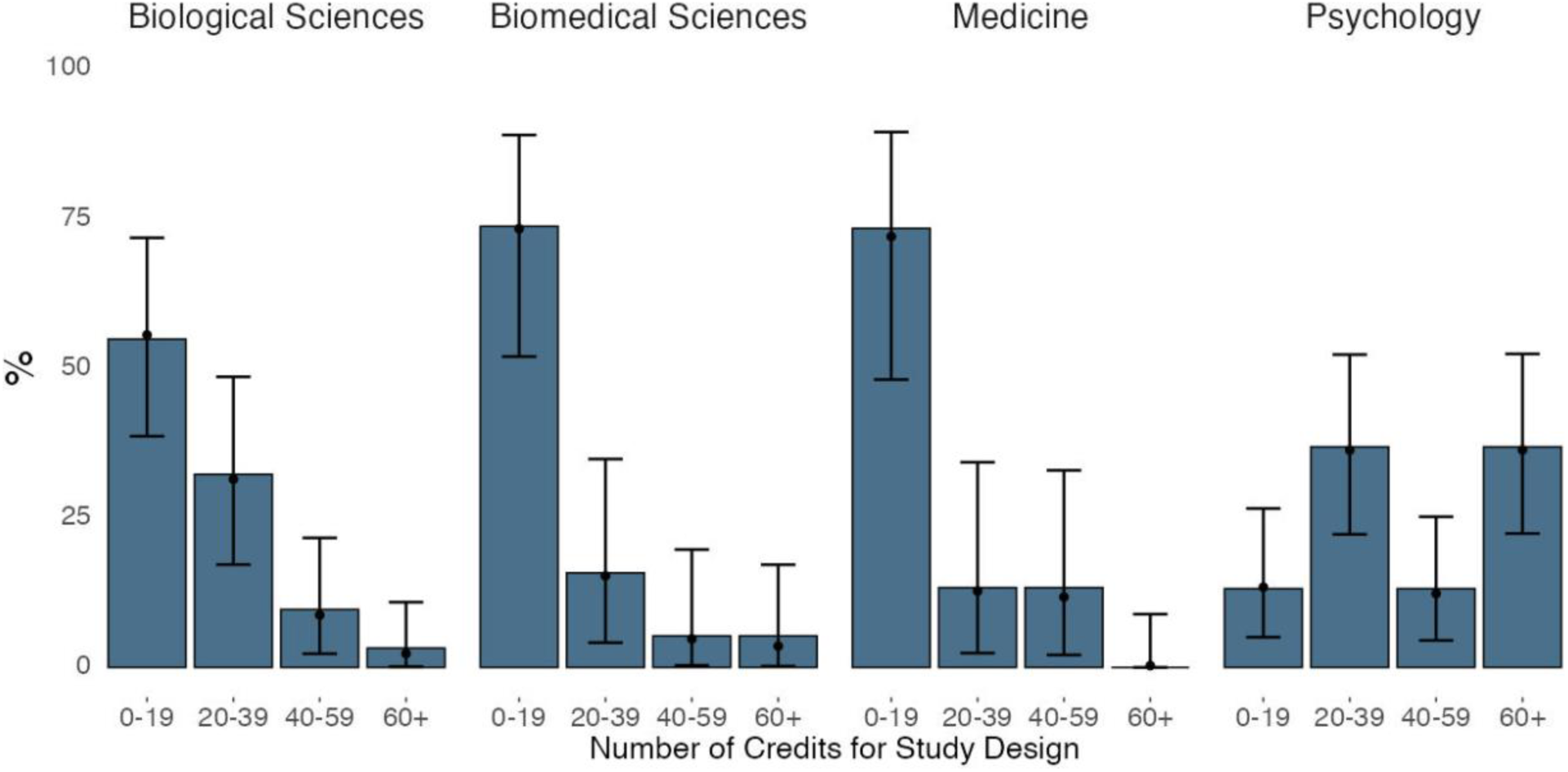
Credits allocated to teaching study design for four disciplines. Y-axis indicates the percent of surveyed programmes within each discipline that devote a given numbers of credits (x-axis) to teaching study design. Blue bars present mean values calculated from the raw data. Points and error bars indicate median values and 95% credible intervals, respectively, calculated from the multinomial model.

Psychology tended to offer more credits in study design than the remaining three disciplines. Only a small proportion of Psychology programmes offered less than one semester of training (0-19 credits, 0.13, 0.05 – 0.26), while they tended to most frequently provide more than one (but less than 2) semesters (20-39 credits, 0.36, 0.22 – 0.52) or more than three semesters (60+ credits 0.36, 0.22 – 0.52) of training. Psychology programmes infrequently offered 40-59 credits in study design (0.12, 0.04 – 0.25).

#### 3.2.2 “How”: How many credits (time) devoted to data analysis?

We followed the same procedure to assess the number of credits devoted to teaching Data Analysis (Table 1B) as we did for Study Design. Therefore, we report results for teaching Data Analysis using four categories of credits.

The number of credits devoted to teaching Data Analysis closely followed patterns observed for Study Design within Biological Sciences, Biomedical Sciences and Medicine. Again, programmes in all three disciplines tended to provide less than one semester (0-19 credits) of training in Data Analysis, but Biological Sciences tends to offer most training, overall (0-19, Biology 0.49, 0.33 – 0.66, Biomed 0.62, 0.40 – 0.81, Medicine 0.65, 0.40 – 0.85; 20-39, Biology 0.32, 0.18 – 0.49, Biomed 0.26, 0.10 – 0.48, Medicine 0.26, 0.09 – 0.51; 40-59, Biology 0.11, 0.03 – 0.26, Biomed 0.004, 5*10^-7^ – 0.08, Medicine 0.05, 0.003 – 0.23; 60+, Biology 0.05, 0.009 – 0.17, Biomed 0.09, 0.01 – 0.26, Medicine 0.003, 1*10^-7^ – 0.11) (Figure 2).

**Figure 2:**
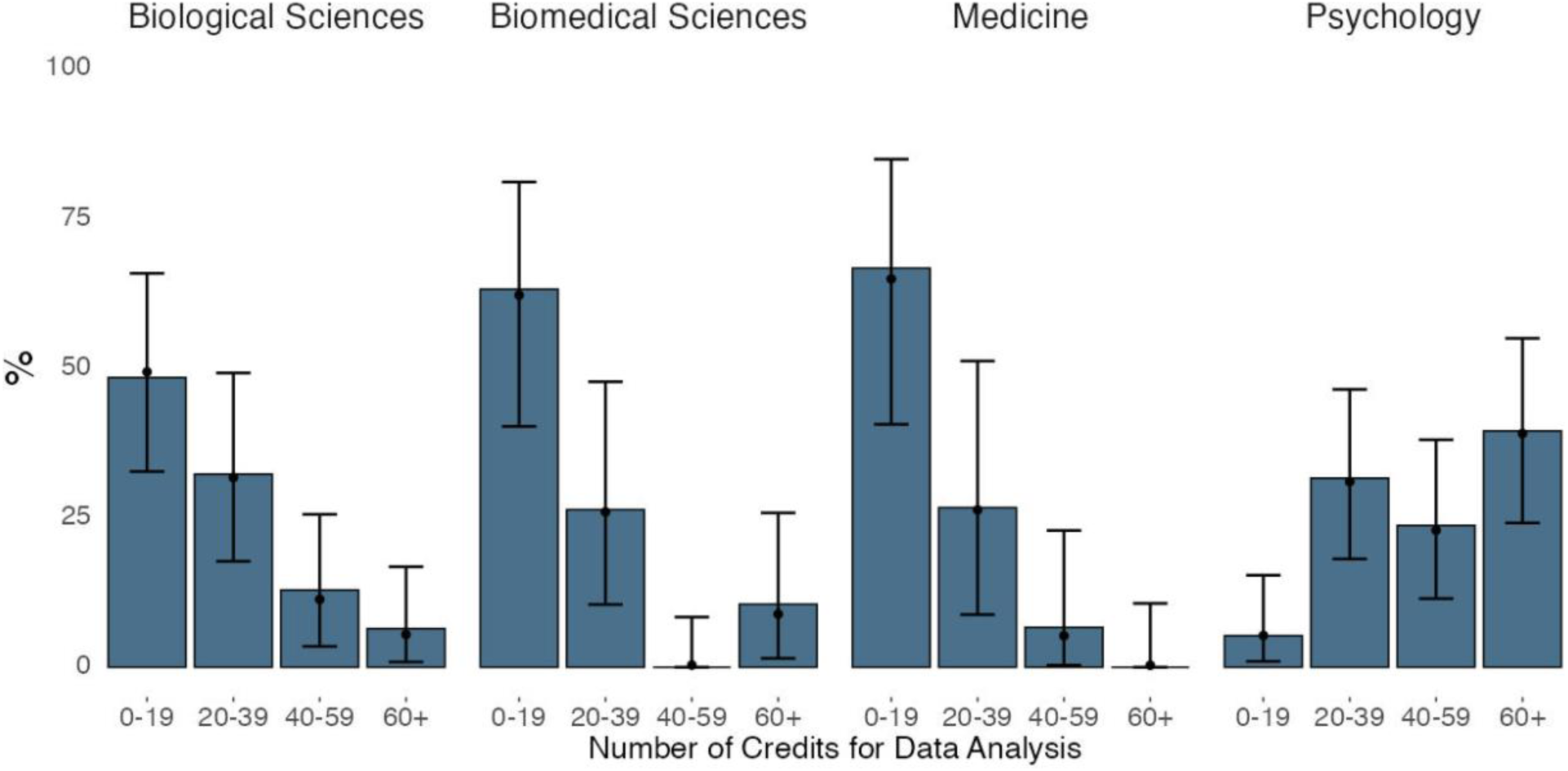
Credits allocated to teaching data analysis for four disciplines. Y-axis indicates the percent of surveyed programmes within each discipline that devote a given numbers of credits (x-axis) to teaching data analysis. Axes, bars, points and error bars presented as in Figure 1.

In contrast, Psychology programmes provide the most credits in Data Analysis training among the four disciplines. Specifically, Psychology programmes rarely provide less than one semester of teaching (0-19 credits, 0.05, 0.01 – 0.15; note lack of overlap in 95% credible intervals with other disciplines for 0-19 credits), but frequently (> 20% probability) provide 20-39 credits (0.31, 0.18 – 0.46), 40-59 credits (0.23, 0.11 – 0.38), or 60+ credits (0.39, 0.24 – 0.55) (Figure 2).

#### 3.2.3 “How”: Teaching perspective: Mathematical vs. Functional

Survey respondents were asked to characterize the dominant approach to teaching using two contrasting perspectives: Mathematical (e.g., teaching the mathematics of the Normal distribution, or proofs of a t-test) vs. Functional (e.g., emphasizing how experimental design matches an appropriate analysis approach, without emphasizing mathematics behind the analysis). Respondents were allowed to select one of five options: (i) Mathematical; (ii) Functional, (iii) an equal balance of Mathematical and Functional, (iv) Both but emphasizing Mathematical, and (v) Both but emphasizing Functional.

Among the 20 available combinations of five responses for four disciplines, five were never selected. Therefore, we collapsed our original five response categories into three categories to reduce instances of unselected categories (from five to one). Our multinomial analysis considered these three levels for the response variable: (i) “Mathematical” (which combined the original responses of “Mathematical” and “Both but emphasizing Mathematical”); (ii) “equal balance of Mathematical and Functional”; and (iii) “Functional” (which combined the original responses of “Functional” and “Both but emphasizing Functional”).

All disciplines adopted a diversity of teaching approaches. Biological Sciences, Medicine and Psychology tended to adopt a primarily functional approach with 75% probability or greater (Biological Science 0.78, 0.62 - 0.90; Medicine 0.87, 0.64 - 0.98; Psychology 0.74, 0.59 - 0.86), but this probability tended to be lower for Biomedical Science (0.64, 0.42 - 0.83). This may reflect a greater tendency for Biomedical Sciences to adopt a teaching approach that equally emphasizes Mathematics and Functional perspectives (0.31, 0.14 - 0.53) compared to Biology (0.19, 0.08 - 0.35), Medicine (0.11, 0.02 - 0.33) and Psychology (0.15, 0.06 - 0.29). A primarily Mathematical approach is rarely adopted in any discipline (Biological Sciences 0.024, 0.002 - 0.107; Biomedical Sciences 0.035, 0.003 - 0.162; Medicine 0.0094, 0.0001 - 0.0906), but Psychology tended to adopt this approach most (0.10, 0.03 – 0.22) (Figure 3).

**Figure 3:**
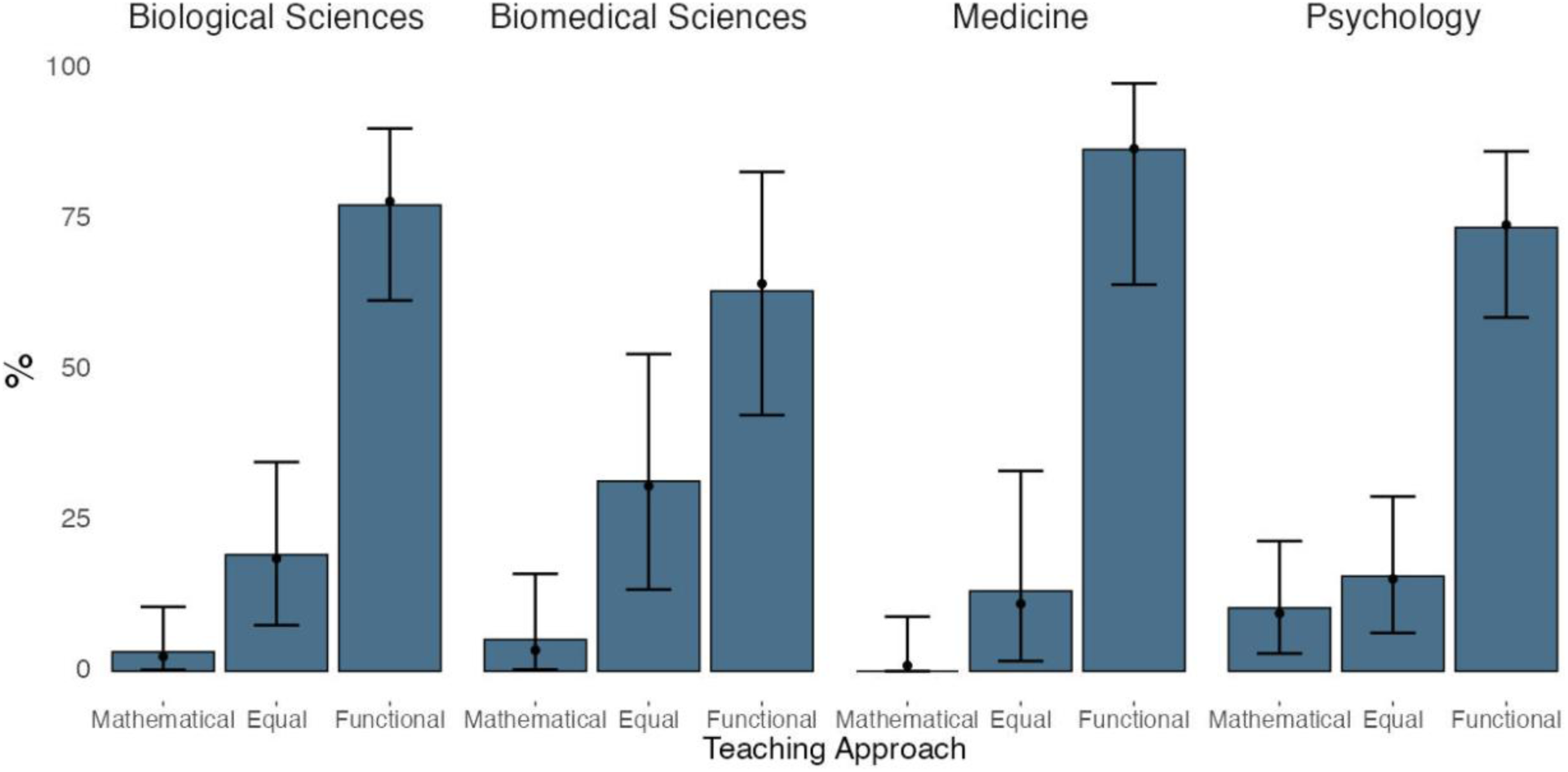
Dominant perspective used to teach study design and data analysis (x-axis) for four disciplines. “Mathematical” and “Functional” indicate predominantly mathematical and functional approaches, respectively (see text for refined definitions); “Equal” indicates an equal balance of Mathematical and Functional perspectives. Y-axis displays the percent of surveyed programmes within each discipline that adopt a given perspective. Bars, points and error bars presented as in Figure 1.

#### 3.2.4 “How”: Packaging content

We documented how degree programmes “package” teaching in study design and data analysis by determining whether programmes provide (i) “One or more teaching units devoted to these topics”, (ii) “Instruction in Data Analysis / quantitative Study Design embedded in teaching unit(s) that encompass additional topics”, or (iii) Both.

Disciplines exhibited different approaches to packaging their teaching in study design and analysis. In Psychology, approximately half (0.52, 0.36 - 0.68) of degree programmes provide instruction solely via teaching units devoted to study design and analysis, while approximately 40% (0.42, 0.27 - 0.58) of programmes both provide units devoted to the topic and embed the topic in teaching units that encompass additional topics. Only about 5% (0.05, 0.01 - 0.15) of degree programmes solely offered teaching in study design and analysis by embedding these topics in more general units.

Like Psychology, degree programmes in Biological Sciences frequently teach study design and analysis both through stand-alone units and by embedding the materials in more general teaching units (0.54, 0.37 - 0.71). Biology degree programmes tend to solely teach these topics via devoted teaching units less frequently (0.19, 0.08 - 0.34) than Psychology. Approximately a quarter (0.26, 0.13 - 0.42) of Biology programmes teach study design and analysis solely by embedding these materials in more general teaching units.

Biomedical Sciences and Medicine tend to be least likely to offer degree programmes with teaching units devoted to study design and data analysis, opting instead to teach these materials in more general teaching units. Approximately a quarter of degree programmes provided teaching in study design and analysis solely via devoted units (Biomed: 0.25, 0.10 - 0.47; Medicine 0.26, 0.09 - 0.51), whereas approximately a third (0.36, 0.18 - 0.59) and a fifth (0.20, 0.06 - 0.44) of Biomedical and Medicine programmes, respectively, provided training via both stand-alone units and embedded approaches. Biomedical and Medicine programmes tended to be most likely to provide training solely via units that integrate study design and analysis with other topics (Biomed 0.36, 0.18 - 0.58; Medicine 0.51, 0.28 - 0.74) (Figure 4).

**Figure 4:**
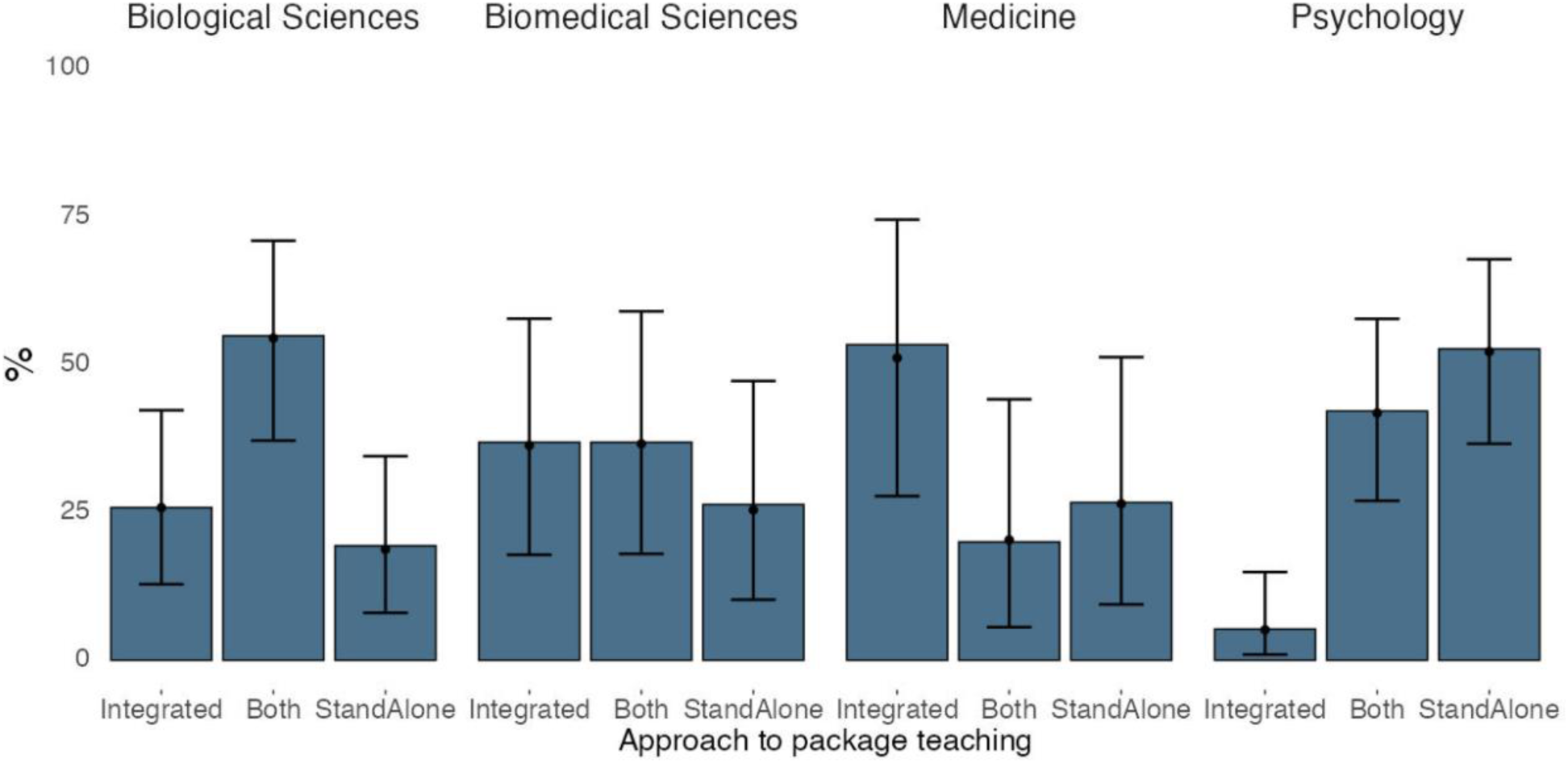
Approach used to package teaching of study design and data analysis (x-axis) for four disciplines. “Integrated”: teaching delivered solely by integrating materials in more general teaching units; “StandAlone”: solely deliver teaching via units devoted to study design and analysis; “Both”: a combination of “StandAlone” and “Integrated” approaches. Y-axis indicates the percent of surveyed programmes within each discipline that adopt a given packaging strategy. Bars, points and error bars presented as in Figure 1.

#### 3.2.5 “How”: Statistical Software

Respondents indicated whether their students use statistical software that is (i) Script-based (e.g., R, Python, SAS, SPSS using syntax), (ii) Push-button-based (e.g., Minitab, JMP, SPSS using drop-down menus, Excel, Prism, Jamovi), (iii) Both, or (iv) Neither.

All respondents indicated that their students use some form of statistical software except for six Medicine programmes that selected ‘Neither’. For simplicity, we excluded the “Neither” category from the analysis but highlight that 6 of the 15 (40%) responding Medical schools selected this option. Our sample of medical schools for this analysis therefore drops to nine.

Patterns of software use varied greatly among disciplines. For example, Biological and Biomedical Sciences tended to adopt opposite practices. Biological Science programmes tended to use script-based software most (0.54, 0.37 - 0.71), push-button the least (0.10, 0.03 - 0.23), and a combination of software types with intermediate frequency (0.35, 0.20 - 0.53). In contrast, Biomedical Sciences programmes tended to follow the reverse pattern (script-based: 0.13, 0.03 - 0.31; push-button: 0.51, 0.29 - 0.72; both: 0.35, 0.16 - 0.57) (Figure 5).

**Figure 5:**
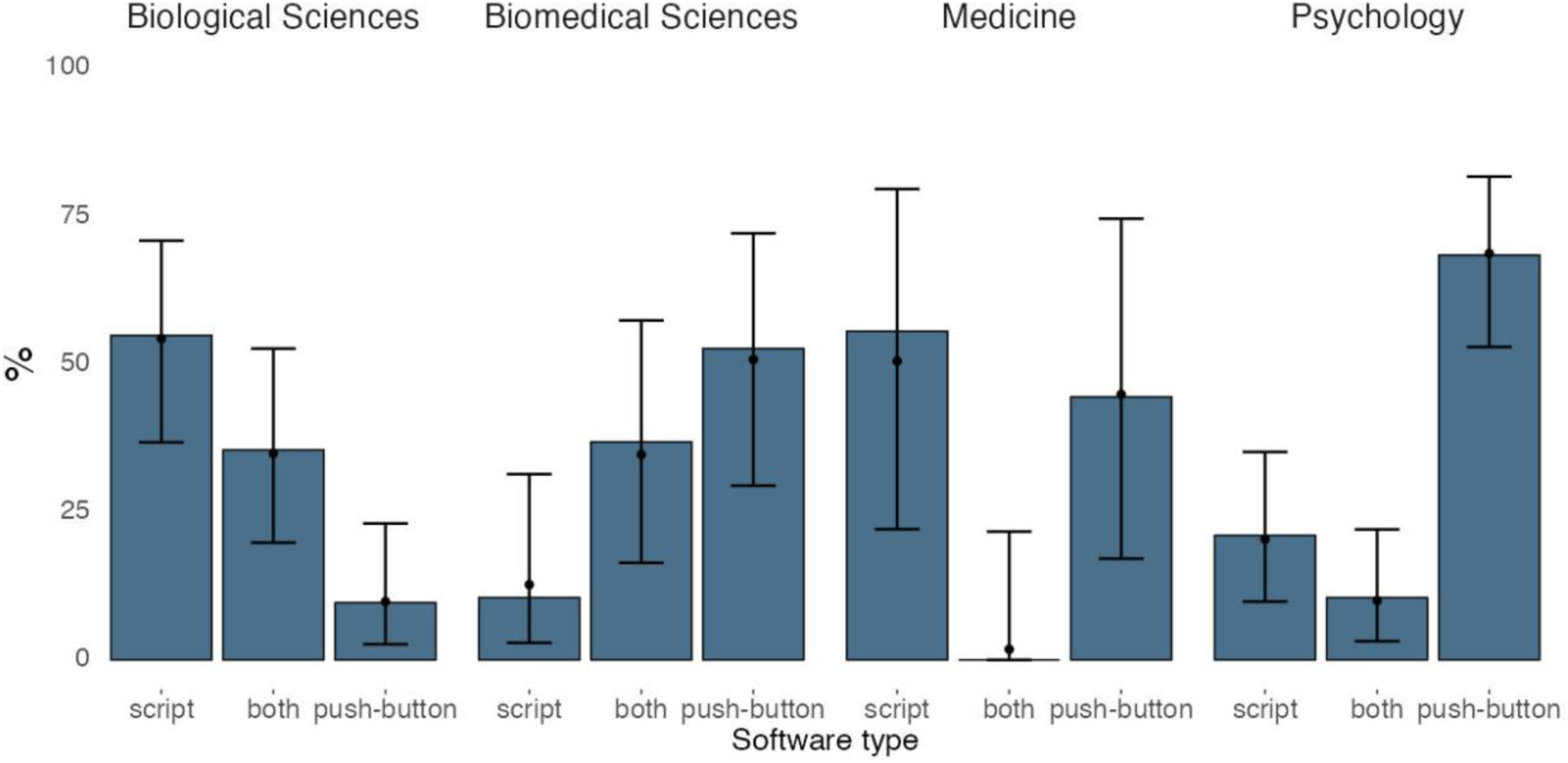
Software type used to teach of study design and data analysis (x-axis) for four disciplines. See text for examples of “script” and “push-button” based software. Y-axis indicates the percent of surveyed programmes within each discipline that use a software type. Bars, points and error bars presented as in Figure 1.

Psychology degree programmes tended to use push-button software more frequently than other disciplines (0.69, 0.53 - 0.82), while a fifth of psychology programmes used only script-based software (0.20, 0.10 - 0.35), and a minority used both (0.10, 0.03 - 0.22).

Among Medicine programmes that did employ statistical software in teaching, programmes tended to use either script-based (0.50, 0.22 - 0.80) or push-button software (0.45, 0.17 - 0.74) with similar frequency. No Medical programme reported using both software types (model estimate: 0.02, 1*10^-6^ - 0.22).

### 3.3 ‘What’ content is taught (Bernoulli model analyses)

Having defined how the different disciplines teach study design and data analysis, we then moved onto asking “what” they taught; these questions were in the format of yes/no/don’t know type answers. As described in the Methods, we omitted “don’t know” responses and analyzed these results using a generalized linear model that assumed a Bernoulli response (“Bernoulli model”).

#### 3.3.1 ‘What’: Statistical concepts

The four disciplines varied little in their approach to teaching statistical concepts (Figure 6). All four disciplines had a high probability of teaching Descriptive statistics, Probability, Distributions, and Estimating with Uncertainty (i.e., concepts of Standard Error and Confidence Intervals). In contrast, all four disciplines were less likely to teach the distinction between hypothesis testing and parameter estimation (typically < 80%) and often did not teach the Central Limit Theorem. Approximately half (or less) of surveyed universities taught the difference between exploratory and confirmatory studies in Biology, Biomedical Science and Medicine, while psychology taught this distinction approximately 80% of the time.

**Figure 6:**
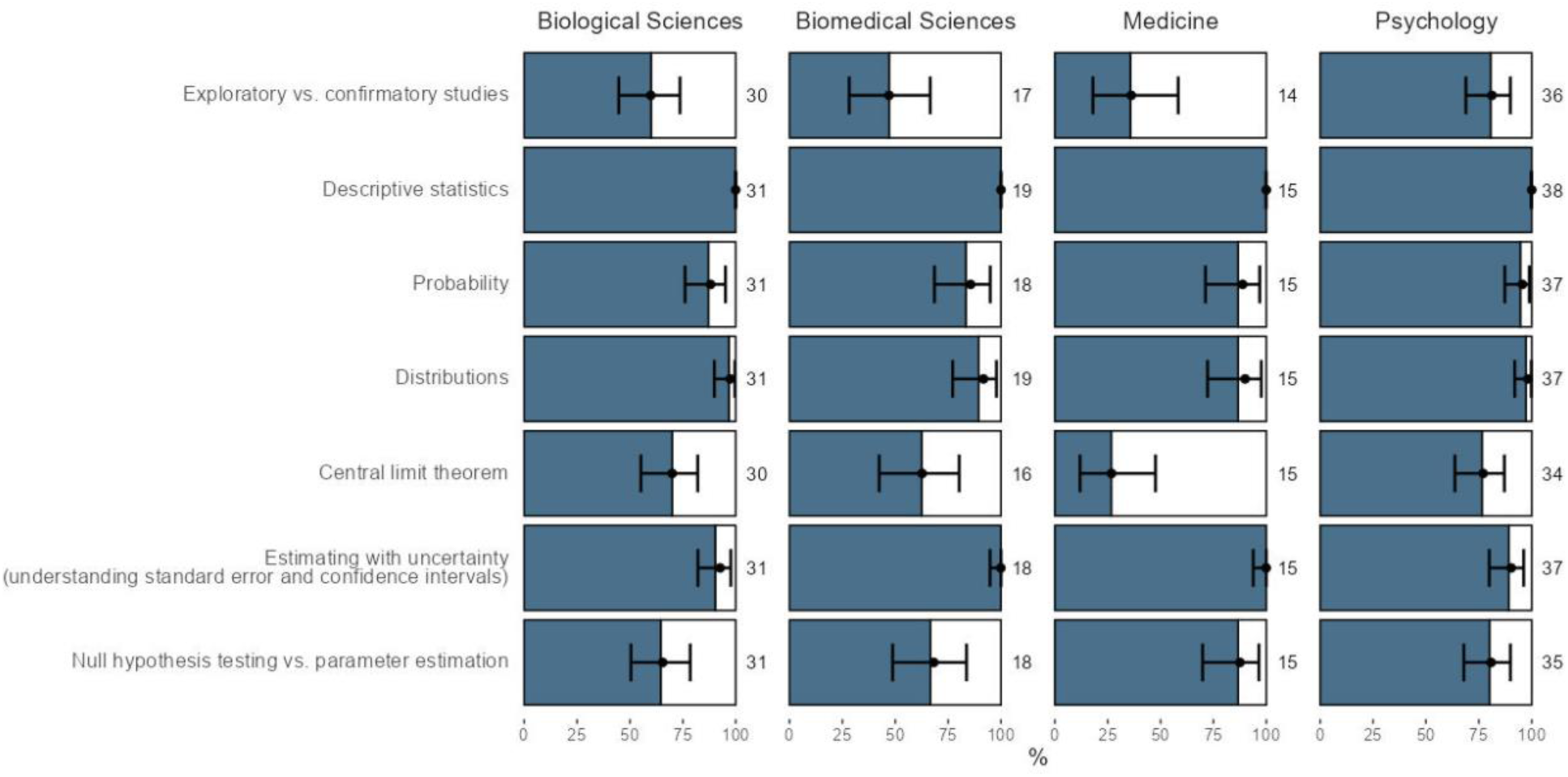
Percent of programmes (x-axis) that teach statistical concepts (rows) for each of four life science disciplines (columns). Values indicate the sample size of data in the box to the left, excluding responses “of “Don’t know” (see Methods). Blue bars present mean values calculated from the raw data. Points and error bars indicate median values and 95% credible intervals, respectively, estimated from Bernoulli models.

#### 3.3.2 ‘What’: Study design

As with Statistical Concepts, the probability of teaching aspects of Study Design differed little among the four disciplines. Broadly speaking, all disciplines displayed relatively high probability of teaching seven topics: (i) Observational vs. Experimental Approaches; (ii) Matching statistical methods to the study design and scientific question or hypothesis; (iii) Selecting appropriate control groups; (iv) Need for replication (but probability < 0.75 of being taught in Medicine); (v) Selecting appropriate Study Materials; (vi) Identifying or avoiding confounding variables; and (vii) the Need for randomization.

Similarly, all disciplines displayed lower probability of teaching six topics. The first two, ‘Blocking’ and ‘Balanced vs unbalanced designs’ are typically taught by half (or fewer) of universities for all disciplines. The latter four topics are known to influence research reproducibility: pseudo-replication (i.e., violation of the assumption of independence or the absence of true replication), consequences of lower statistical power, application of power analysis, and blinding. Biology tends to teach pseudoreplication most (∼ 80%; Biomedical sciences ∼45%; Medicine ∼25%; Psychology ∼45%), while Psychology tends to teach consequences of low power (∼90%) and application of power analysis (∼70%) more than the remaining disciplines. Medicine frequently taught ‘Blinding’ (100%), while Biology (∼70%), Biomedical Science (∼75%) and Psychology (∼80%) did so less frequently (Figure 7).

**Figure 7:**
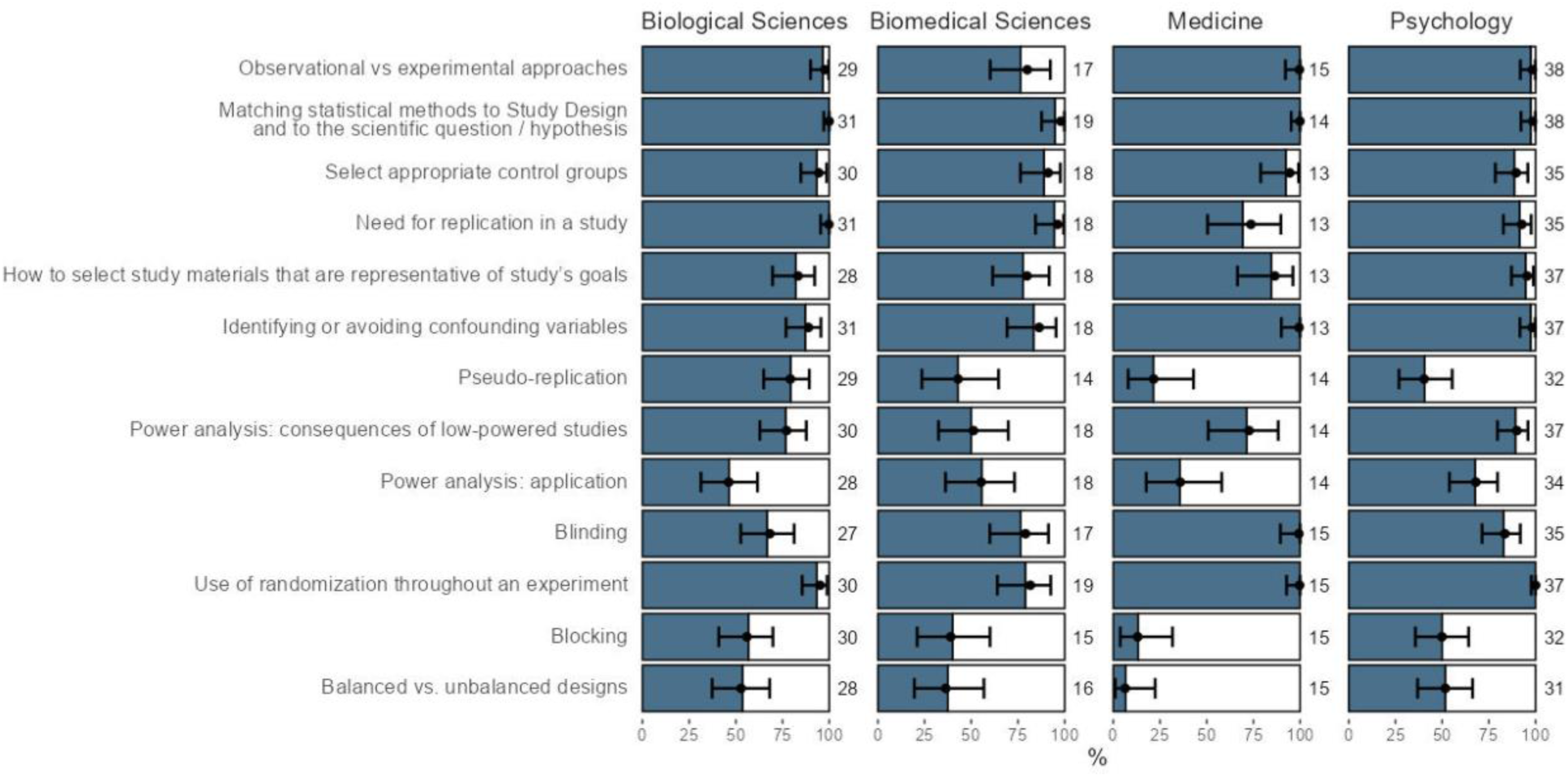
Percent of programmes (x-axis) that teach aspects of study design (rows) for each of four life science disciplines (columns). See Figure 6 for details of interpretation.

#### 3.3.3 ‘What’: Data handling and visualization

The tendency to teach Data cleaning and preparation varied greatly among disciplines. We estimate that approximately 25%, 45%, 80% and 90% of Medicine, Biomedical Sciences, Biological Sciences and Psychology programmes teach this topic, respectively (Figure 8).

**Figure 8:**
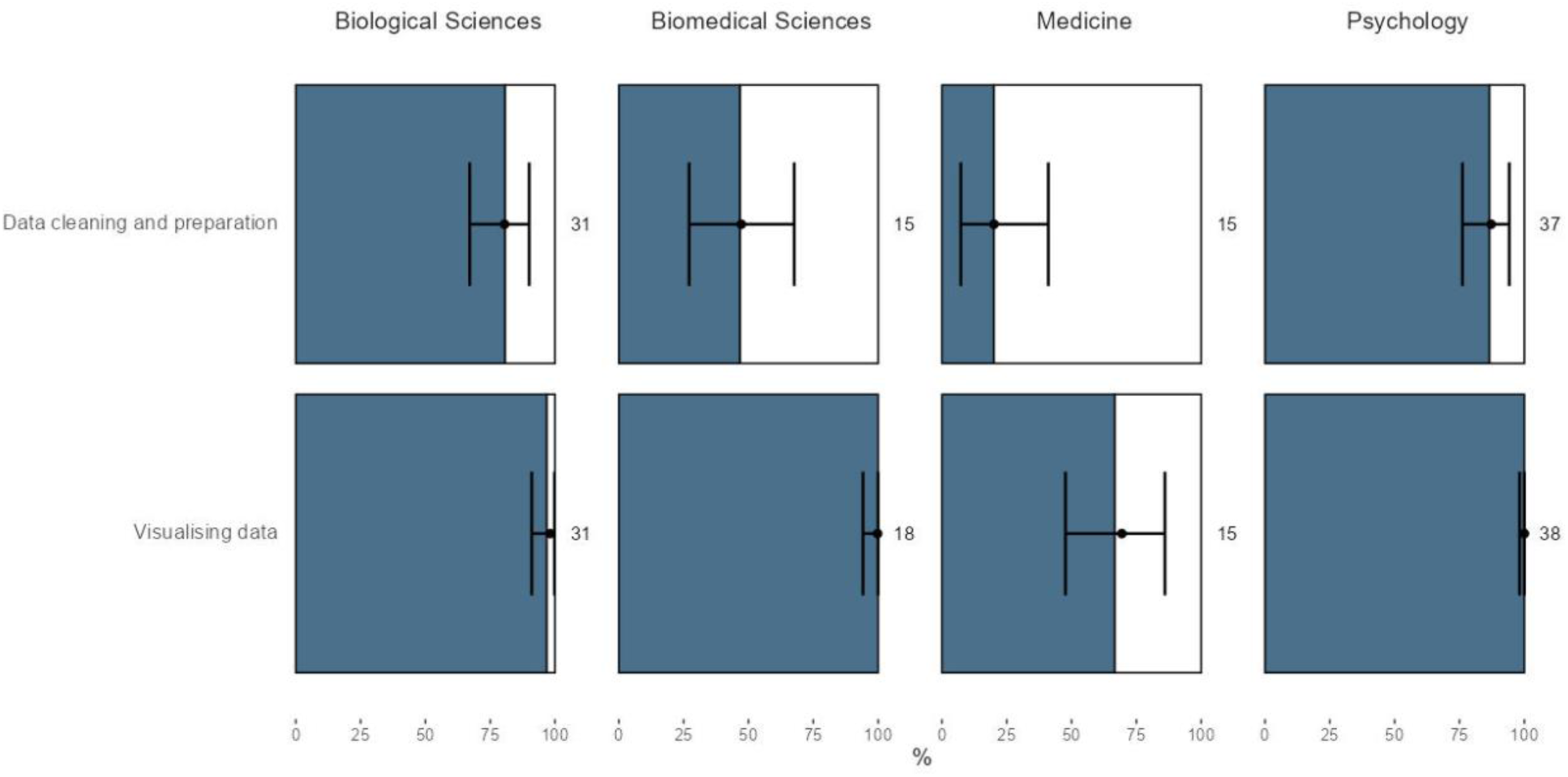
Percent of programmes (x-axis) that teach data handling and visualization (rows) for each of four life science disciplines (columns). See Figure 6 for details of interpretation.

On average, more than 95% Biological Sciences, Biomedical Sciences and Psychology programmes teach Data Visualization, while approximately 65% of Medicine programmes cover this topic (Figure 8).

#### 3.3.4 ‘What’: Statistical tools

Overall, the four disciplines tended to teach similar core statistical tools, while Psychology tended to teach additional topics beyond the core (Figure 9). The data do not suggest a sharp threshold to identify ‘core’ topics. However, we judge that the following (‘core’) topics tend to be taught consistently among disciplines: *t*-tests, frequency tests (e.g., Chi-square), simple linear regression, ANOVA (or 1-Factor GLM), data transformation, non-parametric tests and general linear models with multiple independent variables. Biological and Biomedical Sciences and Psychology sometimes (∼ 25%, on average) teach General linear mixed effects models, non-linear regression, generalized linear (mixed) models, Principal components analysis, and Computational methods (e.g., bootstrapping, randomization tests); Psychology tends to teach these topics most often and Medicine rarely addresses them. Psychology also tends to teach various forms of factor analysis that the remaining three disciplines rarely address. On the other hand, Medicine frequently teaches meta-analysis (> 75%), while the remaining disciplines tend to teach meta-analysis less (Psychology tends to teach it least). All four disciplines rarely teach additional topics included in our survey: Generalized estimating equations, path analysis, structural equation modeling, Likelihood, Bayesian statistics, Machine Learning and Deep learning.

**Figure 9:**
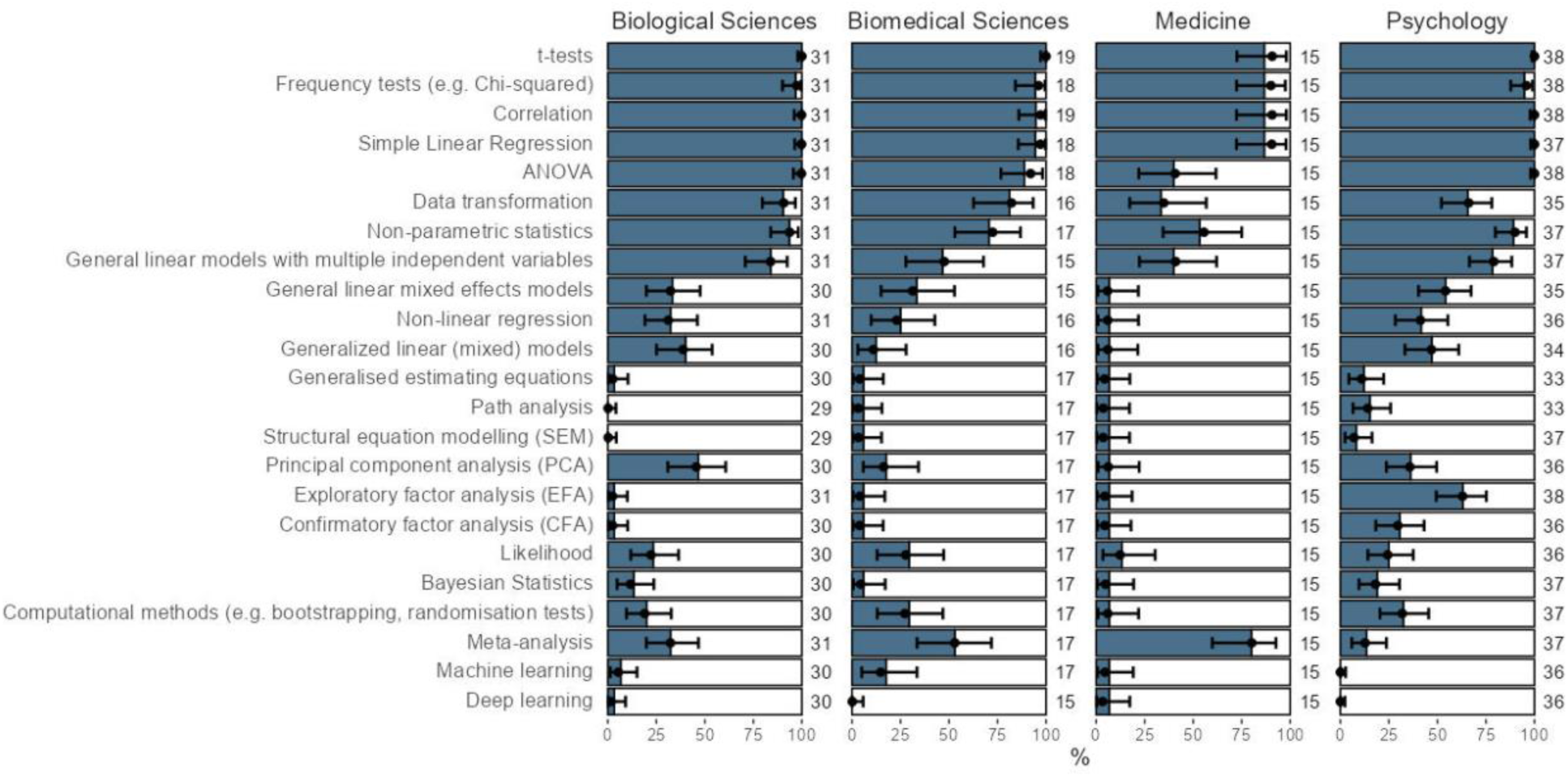
Percent of programmes (x-axis) that teach various topics in data analysis (rows) for each of four life science disciplines (columns). See Figure 6 for details of interpretation.

#### 3.3.5 ‘What’: Data Interpretation

All respondents across the four disciplines reported teaching the frequentist interpretation of results, particularly in relation to *p*-values (Figure 10). To a lesser extent, respondents also reported teaching interpretation in terms of effect sizes and confidence intervals, with Biology doing so the least (∼75%). Similarly, a large proportion of respondents in all disciplines reported teaching students to interpret results using multiple lines of evidence, again with Biology reporting this the least (∼65%).

**Figure 10:**
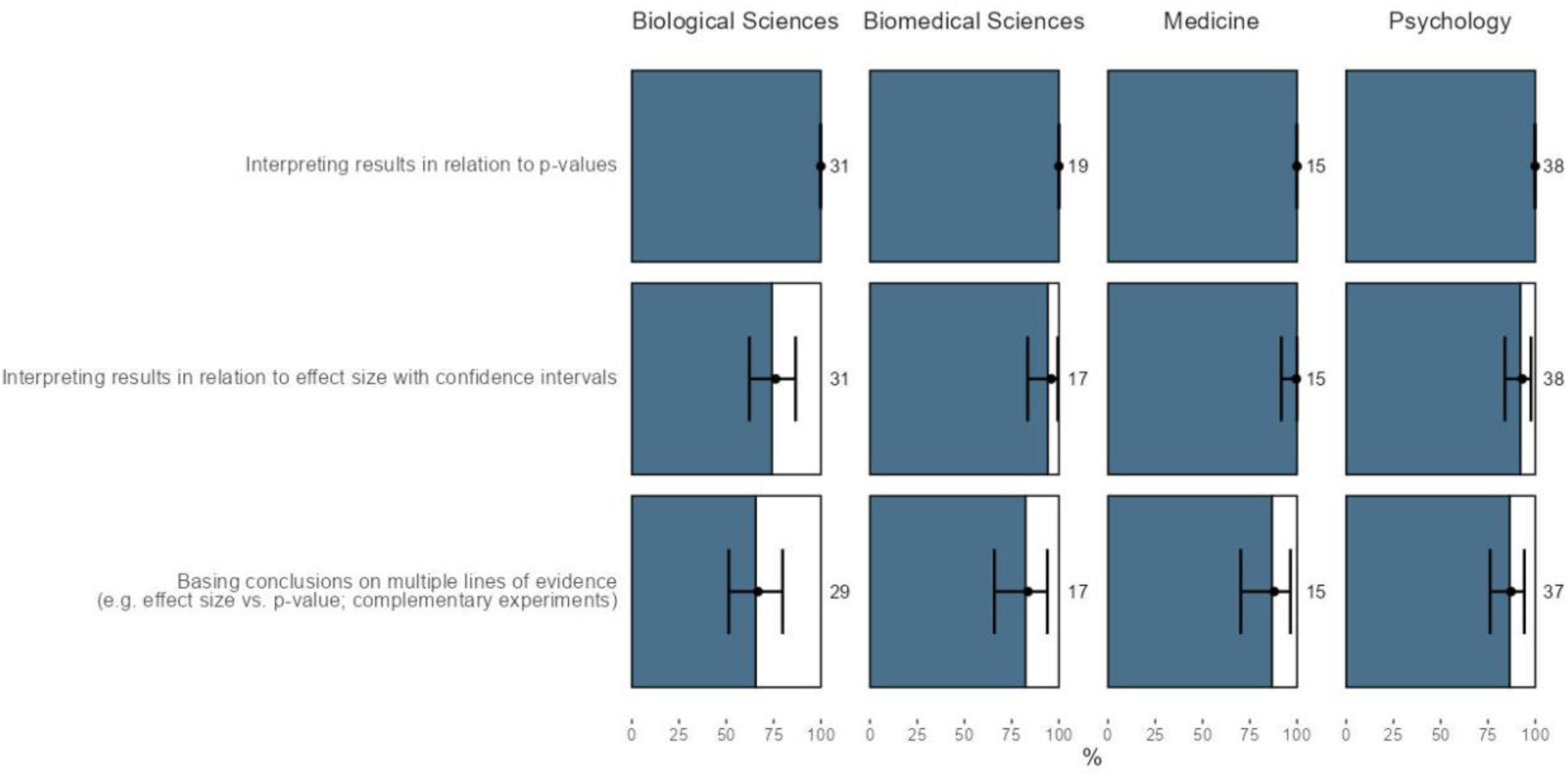
Percent of programmes (x-axis) that teach aspects of data interpretation (rows) for each of four life science disciplines (columns). See Figure 6 for details of interpretation.

#### 3.3.6 ‘What’: Questionable Research Practices

Questionable Research Practices (e.g., decisions made during analysis and interpretation) are not commonly taught, generally, but Psychology tends to teach these practices most (Figure 11). We estimate that 65% (or more) of Psychology programmes teach each of the Questionable Research Practices in our survey. Among the remaining disciplines, only half or less of programmes typically taught most Questionable Research Practices included in our survey. These include: Hypothesizing After Results Are Known (HARKing), p-hacking, rounding p-values, problems arising from unreported variables or covariates or analyses, and adding data after performing data analysis to obtain a more desirable p-value. Topics that tended to receive more attention (but are still typically taught by less than 75% of programmes) include: problems that arise from (i) excluding data or (ii) switching analyses to obtain a more desirable conclusion; not reporting problems with study design, analysis, or conclusions; data fabrication.

**Figure 11:**
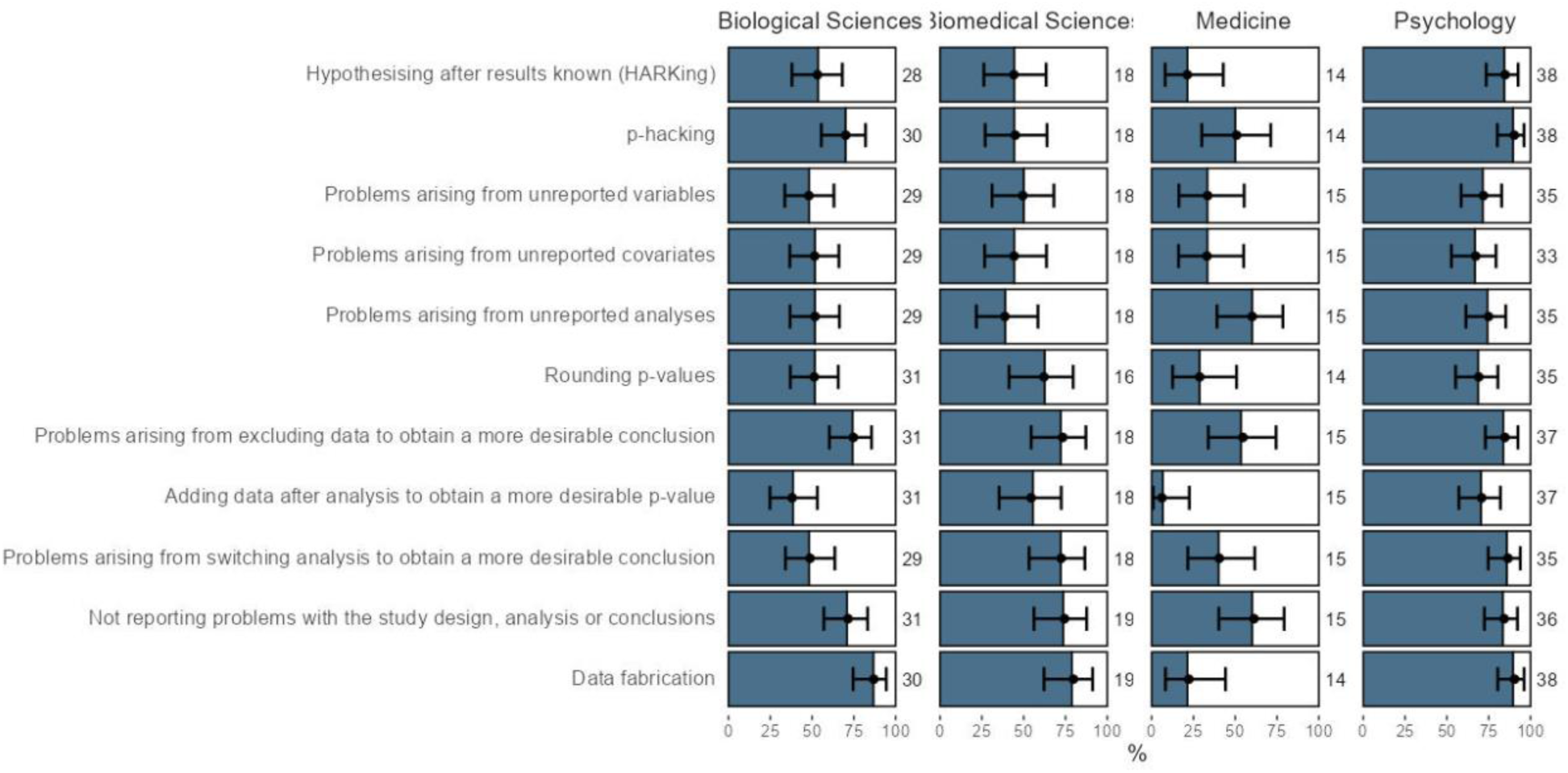
Percent of programmes (x-axis) that teach topics in Questionable Research Practices (rows) for each of four life science disciplines (columns). See Figure 6 for details of interpretation.

#### 3.3.7 ‘What’: Open Research

Teaching practices with respect to Open Research followed similar trends as for Questionable Research Practices, although Open Research topics tended to be taught even less frequently (Figure 12). Psychology tended to teach Open Research most often, where the proportion of programmes that teach a given topic ranged from approximately 10% (Open Notebooks and Metadata) to 80% or greater (Study pre-registration, Data sharing and storage). On average, Medicine appears to teach Open Research topics least frequently. Medicine programmes tend to teach Study pre-registration, Registered Reports, and Appropriate Data Storage most (approximately 50%, 15% and 35%, respectively), with the remaining Open Research topics taught with taught by about 10% of programmes. Biological and Biomedical Sciences displayed similar tendencies to teach Open Research; they prioritized teaching issues related to data (sharing, organization and storage), although typically less than 50% of programmes teach these practices. Typically, 25% or fewer programmes in Biological and Biomedical Sciences teach the remaining Open Research topics.

**Figure 12:**
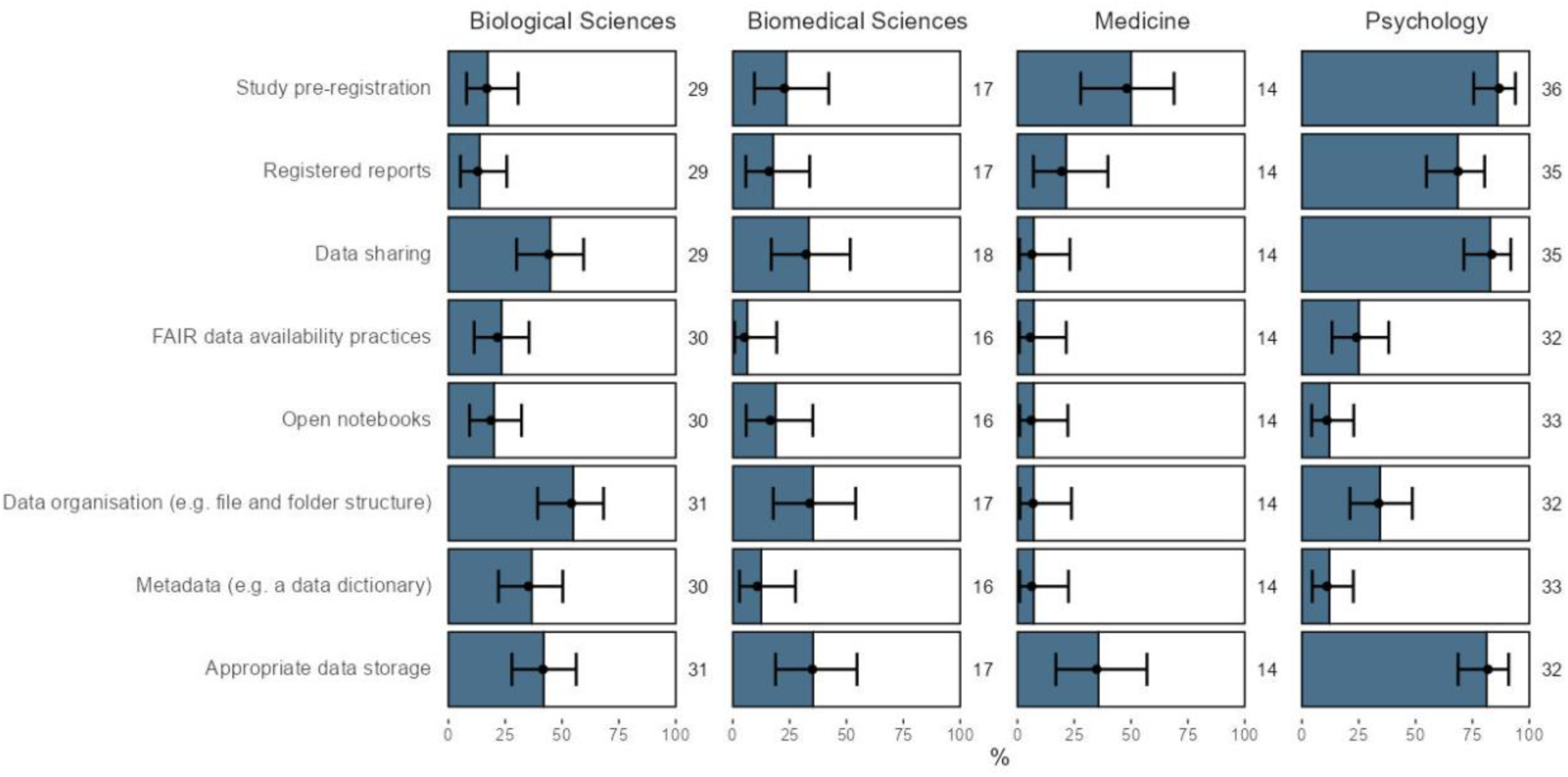
Percent of programmes (x-axis) that teach topics in Open Research (rows) for each of four life science disciplines (columns). See Figure 6 for details of interpretation.

#### 3.3.8 ‘What’: Ethics

All four disciplines frequently taught topics related to Ethics (Figure 13). All Psychology respondents indicated that their programme taught all Ethical practices included in our survey, including Informed consent and participant rights; Ethical data storage and management; Ethical Principles (e.g., respect, competence, responsibility, and integrity). The remaining three disciplines showed similar tendencies to each these teach topics (typically taught by more than 75% of programmes).

**Figure 13:**
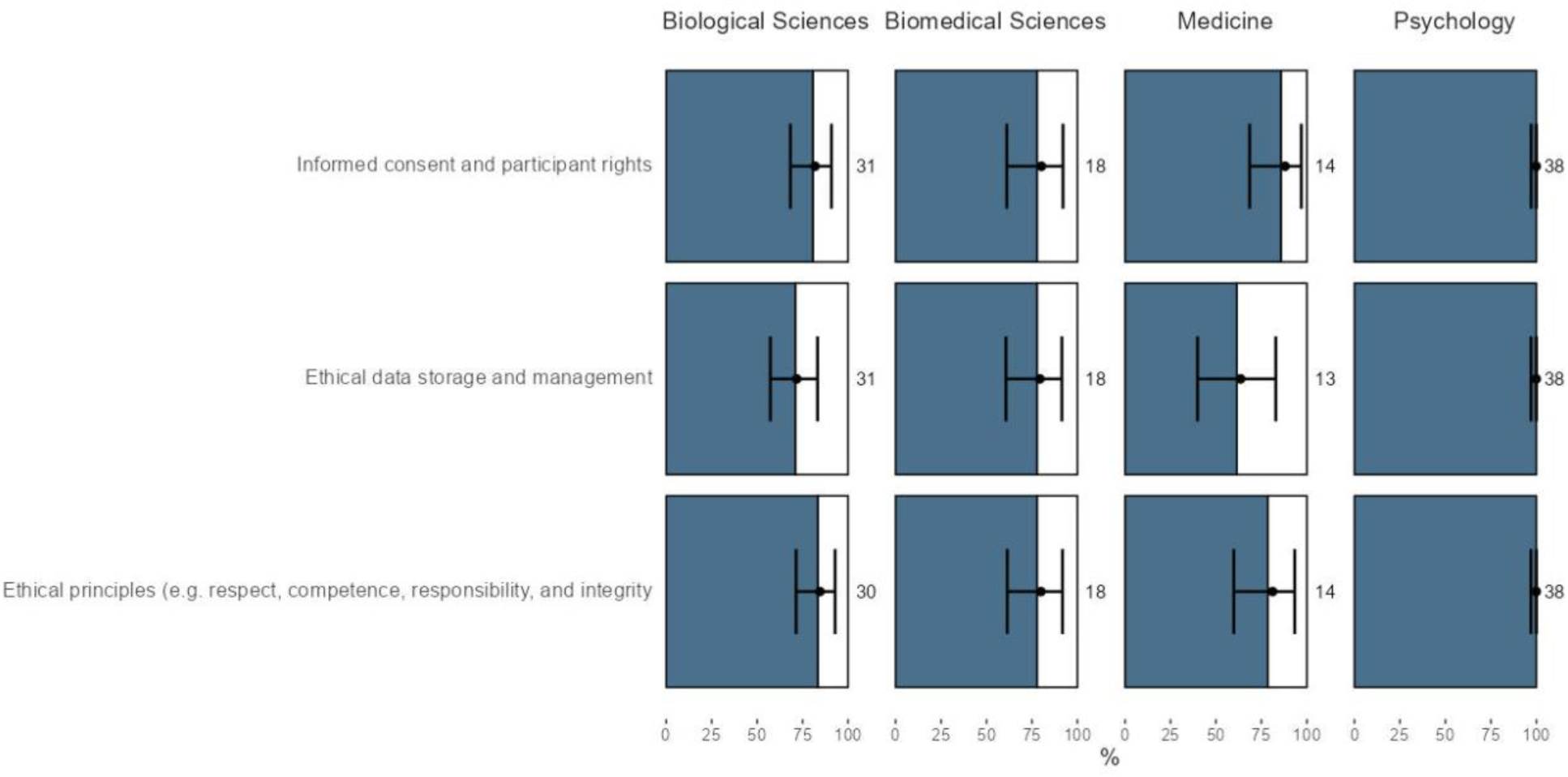
Percent of programmes (x-axis) that teach topics in research ethics (rows) for each of four life science disciplines (columns). See Figure 6 for details of interpretation.

## 4. DISCUSSION

### 4.1 Context and Comparison

Our study characterizes undergraduate training in study design and data analysis across the life sciences for four disciplines in the UK, with an eye on whether training may link to research reproducibility. We contacted all eligible UK departments and obtained an overall 31% response rate (103 survey responses across four disciplines; minimum response rate of 22% for a given discipline). Notwithstanding the universal potential bias that can arise if survey respondents are not a random sample of all possible respondents, we anticipate that our results provide a comprehensive view of current undergraduate training in study design and analysis in Life Sciences across the UK.

A handful of recent, discipline-specific studies of teaching practices provide a benchmark to assess the reliability and generality of our results. For example, Farnell (2023) and the TARG Meta-Research Group (2022) characterized statistics training within UK Medical and Dental Schools and UK Psychology programmes, respectively. Although we did not contact Dental schools, the results of these studies are mostly consistent with our findings. For example, the amount of training we report is in line with that from the TARG Meta-Research Group (2022). Similarly, Farnell (2023) reported no training in statistical software in 55% of surveyed UK Medical and Dental schools, consistent with our estimate of 40% (6/15). Among notable differences, our study reports higher use of script-based software and more frequent teaching of Statistical Power than the TARG Meta-Research Group (2022) analysis of Psychology curriculum. Our study is also in line with studies performed outside the UK, such as Gallo et al. (2019), who reported the frequency that Italian Medical schools teach statistical issues, and Friedrich et al. (2018) who investigated teaching of statistics in American psychology programmes and reported overall similar results for American introductory courses. The overall content and nature of questions will differ among these various studies; topics that overlap between our survey and related surveys are likely a non-random subset of possible survey topics and therefore may bias towards agreement among studies. Nevertheless, general agreement with existing studies supports the robustness (and potential generalizability) of our results, at least with respect to Psychology and Medicine. By contrast, we found few similar studies that focussed on Biological or Biomedical Sciences, except for A’Brook and Weyers (1995), which assessed Biological Sciences but is likely out of date. Overall, available evidence supports our general findings for Psychology and Medicine; our results for Biological and Biomedical sciences are new, and we provide a unique comparison among four life science disciplines. While our survey focuses on the UK, a reproducibility crisis affects scientists from multiple countries and from diverse fields, thus we expect that the insights gained from this analysis may provide insight across a broader range of disciplines and countries.

Our survey reveals considerable diversity in training both within and, in some cases, among disciplines. Our survey did not aim to identify the reasons for this diversity. Nevertheless, we expect this diversity, itself, to stimulate critical appraisal of current teaching within institutions and to provide opportunities for institutions and disciplines to learn from each other to improve undergraduate training and research reproducibility. Strong training in study design and analysis involves both effective delivery and appropriate content. Hence, below, we use our results to discuss key features of “how” training is delivered and “what” topics are discussed in the life sciences and highlight opportunities to improve training in research reproducibility.

### 4.2 Survey Dimension 1: How Teaching Occurs (Delivery of Teaching)

How should a programme teach study design and analysis in the life sciences? A large body of literature addresses this question, often with advice aimed at the level of individual instructors (e.g., Appleton 1990, Hiebert 2007). In contrast, we examine broad, programme-level factors that likely influence teaching effectiveness. Here, we do not seek to provide advice, per se, on ‘how’ to teach study design and analysis because we lack data to assess strategies (e.g., a manipulative experiment that compares approaches). Instead, we present our results to stimulate reflection on teaching practice within institutions and dialogue among disciplines.

#### 4.2.1 Time allocation (Number of credits)

How much time should a programme devote to teaching study design and analysis? Our results highlight great diversity in how individual programmes answer this question, both within and among disciplines, which likely reflects different constraints and priorities among programmes. For instance, UK Medical schools often aim to equip student doctors with skills to critically assess the literature and offer informed advice for their patients, whereas Psychology and Biological and Biomedical Sciences often aim to equip students with skills to perform research (e.g., to complete an honours research thesis). This distinction likely explains some of the difference between Medicine and the other disciplines. However, given the general disciplinary similarity between Psychology and Biological and Biomedical Sciences (including interdisciplinary collaboration, for example, via neuroscience), we find it striking that Psychology tends to devote sizably more teaching time (resources) to study design and analysis than Biological and Biomedical Sciences. Do Biological and Biomedical sciences tend to teach too little? Does Psychology tend teach too much? The extra time devoted by Psychology likely reflects the tendency for Psychology to cover more topics, and that Psychology curriculum is shaped by the British Psycholgical Society accreditation requirements. Not all topics are equally important, however, and teaching topics related to reproducible research may be particularly beneficial. We provide suggestions, below.

#### 4.2.2 Teaching perspective (Mathematical vs. Functional)

Our results suggest that disciplines differ little in the probability of adopting a mathematical vs. functional perspective when teaching study design and data analysis, with most programmes favouring the functional end of the spectrum. However, the teaching perspective can vary substantially among programmes *within* disciplines. Statistics, and the mathematical concepts that underlie it, can be difficult to put into a practical context for a student who has not been exposed to the practical use of statistics before (Stuart, 1995). This often brings students to ask why they need to take a mathematics or a statistics course at all (Colon-Berlingeri and Burrowes, 2011), a view possibly exacerbated by the fact that students might not see a practical use for those concepts in their future career (Danja and Al Quraanb, 2023, Faber and Drexler 2019). The perspective(s) used to teach statistics may impact the issue of mathematics and statistics anxiety; these are two related (although ill-defined and often confounded; Terry et al. 2026) terms indicating the fear experienced by individuals when they are faced with statistical concepts and methods. This can affect a prominent proportion of students (Onwuegbuzie 2003) and can range from mild discomfort to debilitating stress. Mathematical anxiety has also been linked to lower outcomes (Barroso 2021). Switching to a more functional, constructivist approach, including the use of computer simulations and active, project-based learning, may improve students’ confidence and attitudes towards statistics, which could be particularly beneficial for students experiencing anxiety.

#### 4.2.3 How to Package Content (Stand-alone vs. Integrated)

In principle, we can think of two general and contrasting approaches to delivering statistical training to Life scientists. The first is to deliver it in large blocks via a specialised statistics course, or as a substantial part of a more general skills training course. The second is to deliver the material in smaller blocks embedded in and dispersed across their other “core content” courses. Each approach has advantages and disadvantages. The embedded approach can allow students to engage with the statistical material in a more authentic way, as part of their core subject matter and not as an additional “add on”, so long as the statistics content connects to surrounding core material. This emphasises the central role that statistical thinking plays within the life sciences. The more dispersed approach may also avoid overwhelming students who are nervous of quantitative methods by presenting the material in a drip feed manner, allowing time to gain confidence. Finally, by teaching methods when they are required and within the context of the other course material it emphasises the value that these tools play in real world settings. However, this approach also comes with risks. When material is embedded in other courses, it may be more difficult for students to gain a critical mass of knowledge, with a risk that they have forgotten previous material before they encounter the next set. The dispersed nature of the training may also make it harder for students to “join the dots” and see the content as a coherent body, hampering broader understanding. From a practical point of view, when material is delivered in a single large block, it is easier to ensure a consistent approach and terminology, than when material is delivered in multiple courses that are potentially led by different people. Finally, it may be harder to ensure that enough space is dedicated to the study design and analysis material in competition for time spent teaching other, course specific, content: this presents a risk that as courses develop, pressure to deliver more core content leads to erosion of the statistical training time. This may be particularly the case if lecturers and course organizers do not feel particularly confident teaching this material within their course.

In this context, our results reveal large variation in how programmes package their content in study design and analysis both within and among disciplines. For example, within both Biological and Biomedical Sciences, approximately a quarter (or more) of programmes teach study design and analysis only via integrating these materials in more general courses, while the remaining programmes have teaching units devoted to this topic (and some programmes additionally integrate materials into general courses). On the other hand, Psychology solely uses the ‘integrated’ approach less frequently than other disciplines (note lack of overlap of 95% credible intervals among disciplines for ‘Integrated’, Figure 4), and favours approaches that include modules devoted to the topic. Psychology may frequently use devoted units to accommodate greater time spent teaching these topics. As trade-offs exist between adopting stand-alone vs. integrated teaching approaches, programmes that adopt a hybrid of these two approaches may reap the most benefits.

#### 4.2.4 Software Used (Script-based vs. Push-button)

The probability of using script- vs. push-button-based statistical software (or none) varied within and among disciplines; Biological Sciences and Psychology tended to use script-based and push-button software, respectively, more than other disciplines. Several competing factors likely contribute to this diversity. On one hand, push-button software has a lower ‘learning curve’ than script-based software, which affords more opportunity to focus on teaching concepts (rather than teaching the software). Also, staff often teach software that they already know. On the other hand, our experience is that the learning curve of script-based software is smaller than anticipated (see also Tucker et al. 2023). Learning to code can be a separate skill from learning statistics (Auker and Barthelmess 2020), but careful design avoids the cognitive overload of teaching a programming language while also teaching data analysis. On the other hand, learning to code can be integral to learning statistics, rather than separate from it. For example, simulating data allows teachers and students to enact statistical concepts in practice, and writing code for a statistical model can formalise predictions and hypotheses; learning to code can make abstract statistical ideas practicable. Moreover, using a script-based language provides benefits unavailable from push-button software. For instance, employers increasingly value coding skills in themselves; learning to use scripts provides students the skills and opportunity to share code used for analyses (a common requirement by journals and funding agencies); importantly, script-based software also benefits reproducibility of analyses and is key to Open Research in life sciences (Toelch and Ostwald 2018).

### 4.3 Survey Dimension 2: What Is Taught-Content of teaching

We designed our survey to address most currently taught topics in study design and analysis across life science programmes, plus topics related to reproducible research. We did not aim to create an exhaustive list of all desirable or possible topics. For example, the teaching goals in a Statistics department would likely differ from those in Life Sciences, as would their list of teaching topics and perspectives. We expect, however, our results can adequately help instructors critically appraise teaching practices within their own discipline and others.

We believe that the most frequently taught topics in our survey comprise much of a ‘typical’ statistics course within Life Sciences. These include data visualization, descriptive statistics, distributions, standard errors and confidence intervals, basic statistical tests (e.g., t-tests, simple regression), observational vs. experimental approaches, matching a statistical test to an experimental design, establishing controls, replication, and use of randomization with experimental design. While these topics form the cornerstone of understanding study design and statistical analysis for most life scientists globally, few of these topics are associated with concerns for reproducibility, with a few exceptions (e.g., lack of randomization jeopardizes reproducibility; Macleod et al 2008).

In contrast, our survey identified a variety of topics that are taught relatively less frequently and are linked to reproducibility. We highlight these topics, below; they inform our subsequent “suggestions” and can inform self-reflection in teaching practice.

#### Exploratory vs. confirmatory studies –

Loosely speaking, these terms correspond to ‘hypothesis generating’ and ‘(*a priori*) hypothesis testing’, respectively (Schwab and Held 2020). A lack of distinction, or confusion between these two scientific approaches can lead to Hypothesizing After Results are Known (HARKing; Kerr 1998, Schwab and Held 2020), a questionable research practice that jeopardizes reproducibility (John et al 2012; Fraser et al 2018). Typically, less than half of Biological, Biomedical and Medicine programmes address this topic. Researchers and science students need to understand (i) that exploratory vs. confirmatory studies are complementary approaches that contribute equally to science, (ii) the consequences of confusing them, and (iii) methods to transparently articulate the goal of their science (see Open Research, below).

#### Null hypothesis testing vs. parameter estimation –

For many, ‘null hypothesis testing’ equates to examining p-values whereas ‘parameter estimation’ refers to estimating a parameter or ‘effect size’ (e.g., estimating the slope of a relationship between two variables, or estimating the difference between the averages of two treatments). Our survey indicates that training often does not address differences between these two subjects. In some cases, a study may aim to estimate a parameter because its value provides insight into biological processes, and p-values only play a secondary or negligible role (e.g., estimating ‘heritability’ of a trait; Kruuk et al 2000). However, ‘testing hypotheses’, in a general sense, should rely on both ‘estimates’ and p-values. Consider an experiment that yields a small p-value for a treatment, but also reveals that the treatment has a small ‘effect size’. The p-value suggests that the treatment has an effect, which may support the hypothesis, but the effect size may suggest that the effect is unlikely to (fully) explain the phenomenon of interest. The opposite scenario can also occur (e.g., Amrhein et al 2019). These examples highlight the crucial difference between ‘statistical’ significance and ‘biological’ significance. Early career researchers need to understand that over reliance on p-values can lead to incorrect conclusions. More generally, p-values are often misunderstood or misused, and increased attention on effect size can clarify interpretation of results (Amrhein et al 2019; Wasserstein et al 2019; Jordan et al 2025). This shift in focus forms part of the ‘new statistics’ movement (e.g., Cummings 2013), however, adopting this perspective has been slow in some disciplines (e.g., Freidrich et al 2018).

#### Pseudo-replication –

Pseudo-replication involves the violation of a statistical test’s assumption of independence (e.g., not accounting for repeated measures or nesting of subjects), or where treatment effects are not replicated (Hurlbert 1984, Lazic et al 2018; Ruxton and Colegrave 2016). This error stems from poor experimental design (when treatment effects are not replicated) or choosing inappropriate statistical methods, which artificially inflates sample sizes; this inflation tends to falsely decrease p-values and standard errors, thereby increasing false positive rates (Type 1 errors). Pseudo-replication occurs frequently in life sciences, where commonly used experimental designs (e.g. repeated measures) are “at risk” of pseudo-replication (Eleftheriou et al. 2025). For example, Lazic et al (2018) estimate that 46% (95% CI = 38%–53%) of animal studies (with a focal experimental design) had pseudo-replication, while a third of studies (32%; 95% CI = 26%–39%) provided insufficient information to judge whether pseudo-replication occurred. The frequency of published, pseudo-replicated research may decrease following greater awareness (e.g., ecology, Heffner et al. 1996), which argues for greater attention to this topic in life science and methods to address it (e.g., see Mixed effects models).

#### Mixed effects models –

This highly flexible statistical technique is typically taught in less than 50% of programmes across disciplines. While researchers use this technique for myriad purposes, we highlight it because it provides a method to deal with pseudo-replication. Indeed, a recent study attributes a drop in rates of pseudo-replication from 38% to 23% for one area of research over 10 years to greater adoption of this technique (Whitehouse et al. 2024; Waller et al. 2013).

#### Power analysis

Low power plagues research across life science disciplines (e.g., Neuroscience, Button et al. 2013; Ecology and Evolution, Parker at al 2016; Psychology, Open Science collaboration 2015), but only about half of programmes in Biological and Biomedical Sciences and Medicine and three-quarters of Psychology teach the consequences of low power (e.g., inflated published false positive rates and effect size estimates) or methods to conduct power analyses. Early career researchers require greater training in these topics to design appropriately powered studies and to avoid mis-informed arguments, such as, “I found a significant result with large effect size despite having low power, so it must be important”. Similarly, practices like choosing sample size based on what was previously used in the literature, likely stem from misunderstanding of this concept.

#### Blinding and randomization –

Randomization and blinding form cornerstones of study design because they reduce bias, and studies that lack these practices can yield exaggerated effect sizes (e.g., Macleod et al 2008). These topics provide interesting cases because, while most life science programmes teach randomization and blinding (see Results), published papers often fail to report blinding and randomization, making it difficult to know whether those practices have actually been implemented (Holman et al 2015, Macleod et al 2015, Devereaux 2004).

#### Questionable Research Practices –

QRPs involve decisions that reduce the reproducibility of (potentially) otherwise ‘well-designed’ experiments that have been analysed using appropriate statistical methods. For example, a researcher might correctly apply a series of statistical tests to a dataset, but then only report a subset of analyses; this practice conceals the number of statistical tests performed and the potential for ‘false positives’. Similarly, a researcher might omit details around problematic variables, covariates or analyses, or they might not report that they switched analyses to reach what they considered a more desirable conclusion (or even a false one, Simmons et al., 2011). Alternatively, an author might report an exploratory study as if it was confirmatory (HARKing), which mis-represents the study’s approach and misplaces confidence in conclusions. Without training in QRPs, many researchers and students will not know that QRPs are problematic or why. Hence, students and researchers need to develop the ‘soft skills’ to navigate such decisions throughout the research process, in addition to the ‘hard skills’ of study design and applying ‘statistics’, per se (Clark et al 2025). Psychology programmes often (around 75%) provide such training, while those in Biological and Biomedical Sciences and Medicine do so less frequently.

#### Open Research –

Open Research is a vast topic; our survey focussed on subjects that concern data accessibility and measures to improve transparency (e.g., to reduce the use of QRPs, or to clarify choice of sample size). Teaching on Open Research varied greatly both among disciplines and among topics within disciplines. For example, Psychology frequently provided training in study pre-registration and registered reports while Biological and Biomedical Sciences did so rarely. On the other hand, all disciplines infrequently provided training in FAIR data availability practices. As for QRPs, training in Open Research would complement standard training in study design and analysis to improve research reproducibility.

#### Data cleaning and preparation –

Cleaning and preparing experimental data for analysis is a key fundamental step that can impact all subsequent analyses and can take a significant amount of time (∼40%, e.g. according to Anaconda’s 2022 State of Data Science Report). This is therefore a very important skill, and one that is highly valued among employers. Good command and appropriate sharing of these steps is therefore key for reproducible research, allowing others to obtain the same results starting from the raw data. As such, our survey indicates that this topic is often not taught (e.g., < 50% in Biomedical Sciences), perhaps due to the common practice (in our experience) of using simple “toy” datasets when teaching data analysis in the life sciences, which do not reflect the complexities of real data.

#### Uncommonly taught topics

Some topics, such as the Central Limit Theorem, ‘blocking’, and ‘balanced vs unbalanced designs’, appear to receive little attention. While these topics are not known to (directly) affect reproducibility, increased teaching of these topics might benefit reproducibility by providing a deeper general understanding of statistics and inference. We lack data to assess this possibility but encourage instructors to weigh potential benefits (or costs) of teaching these topics given time and resource limitations.

### 4.4 Suggestions

Our survey reveals that topics with known links to poor reproducibility also tend to be taught infrequently. In this light, undergraduate (and possibly graduate) programmes may benefit by shifting emphasis from teaching “data analysis” to teaching “skills required to deliver reliable conclusions”. This approach rests on the premise that many research programmes rely on statistics no more complex than a t-test yet may still yield poorly reproducible research. Even with ‘simple’ statistics, low reproducibility may result from, for example, lack of distinction between exploratory vs. confirmatory research, poor experimental design (e.g., low power, pseudo-replication, lack of randomization or blinding), adopting questionable research practices, or misunderstanding of the use of p-values vs. effect sizes when drawing conclusions. Therefore, programmes may benefit if training begins by focusing on how to produce reliable and reproducible results for the simplest statistical test; the training would include causes of low reproducibility (and their remedies) as well as foundational skills in study design and statistics (e.g., learning to think in terms of probability). With this foundation in place, training could then expand to include more complex statistical tests and the accompanying principles of experimental design (e.g., how to design a longitudinal study). This approach may sacrifice statistical complexity for foundational principles in time-limited curricula; however, it (1) provides a foundation upon which teaching more complex statistics can build and (2) may equip students with a deeper set of transferable skills that emphasize how to think scientifically and that will facilitate their learning of more complex tools when they need them. Moreover, this approach reflects a recent shift in scientific culture (e.g., increase in study pre-registration), which highlights effective and ethical scientific thinking and planning before collecting data; teaching open and reproducible research can engage students, impact how they perform and consume research, and develop transferable skills (reviewed by Pownall et al 2023).

Our proposal partially differs from other recent suggestions for how to improve training in research methods. For example, Gross et al (2023) aimed to identify skills and concepts in quantitative methods for (graduate) biomedical students. They focused on topics such as conceptual and methodological aspects of statistics, computational methods and modelling – all topics that deal with existing data – but did not address issues that relate to producing (reliable) data, which we prioritize. On the other hand, Thibault et al. (2024) presented results and suggestions that more closely align philosophically with our own suggestions. They conducted a Delphi study that sought consensus among participants to determine teaching priorities with respect to research methods training in undergraduate psychology programmes. Consistent with our suggestion, they also “challenge the null-hypothesis-centric approach taken in many research methods curricula … [and place] importance on ensuring students develop deeper understanding of research skills’. Moreover, their study participants reached consensus that several topics related to reproducibility were high teaching priorities, such as sources of bias, effect sizes, QRPs, and confirmatory vs. exploratory research. However, some topics that we prioritize in our study were not agreed as high teaching priorities in theirs, such as blinding and randomization, sample size calculations, and pre-registration.

### 4.5 Conclusions

We compare training in study design and analysis for four life science disciplines across the UK, and report the only modern results for Biological or Biomedical Sciences. Our results reveal large variation both within and among disciplines with respect to the amount of training provided, the teaching practices used, and the content delivered, but do not inform teaching quality in other respects. These results provide a resource to stimulate self-reflection on training provided by university programmes and can facilitate opportunities for disciplines to learn from each other. Our results are generally consistent with other, discipline-specific, studies within and outside the UK, which suggests both that our results are robust and may inform training beyond the UK.

Strategies to improve research reproducibility involve action on multiple dimensions (Munafo et al. 2017), many of which lie outside the scope of our survey. However, our study highlights a training gap in research methods related to reproducibility and therefore provides resources to update training of early career researchers. We highlight topics that are infrequently taught but are important to reproducibility and suggest that undergraduate training switch from a focus on ‘data analysis’ to ‘skills to produce reliable conclusions’.

Our personal experience suggests that the content taught within an academic department often reflects perceived priorities and views of the staff that do the teaching (notwithstanding constraints on teaching practice). Therefore, we anticipate that changes to undergraduate training that promote reproducible research may not only offer useful transferable skills and improve research by future researchers but may also ‘trickle up’ to influence how established academics perceive and conduct their own research.

## Supporting information

Supplemental Results

## 5. ETHICS

We obtained Ethical Approval for our research from the School of Philosophy, Psychology and Language Sciences at the University of Edinburgh (ref 326-2223/1). The Ethics request specified that we would use online surveys administered via Qualtrics or offer an option of a phone interview, if requested. The request also specified that participants would be asked to provide their name, university and subject area their answers refer to, and what their role is in teaching study design and analysis, and optionally their email address if they consent to be contacted with further questions. We clarified that (1) we will only keep this information to facilitate analysis (e.g., to contact respondents for clarification) and to deal with any queries that arise from our publication; (2) all presented data will be anonymized, so that personal data will not be available outside of our team; (3) we will delete all personal data one year after we have completed all publication derived from this study. We allowed participants to withdraw from the survey study after data collection, and they would have one month from participating to do so. Participants were not paid for their participation. However, they were offered the opportunity to join the project (e.g., as a collaborator) and to attend workshops (12 June, 2024, Manchester UK, 9 January, 2025, Edinburgh UK) based on our survey findings.

## 6. SUPPLEMENTAL METHODS

### 6.1 Creating a list of eligible universities

Our list of universities that offer Psychology matched the list on the British Psychological Society website (124 universities).

We used the GMC website [https://www.gmc-uk.org/education/how-we-quality-assure-medical-education-and-training/evidence-data-and-intelligence/awarding-bodies-and-new-schools] to define a list of GMC-accredited medical schools.

The list of eligible universities in the biological and biomedical sciences is mainly based on data published by the Higher Education Statistics Agency (HESA; https://www.hesa.ac.uk/data-and-analysis/students/what-study), the most comprehensive by-subject list of UK universities available.

HESA’s groupings to classify subjects do not always match our definitions, particularly across biomedical sciences and medicine, so we downloaded student enrolment data for all 4 disciplines ((a) Medicine and dentistry; (b) Subjects allied to medicine; (c) Biology and sport sciences; (d) Psychology) and rearranged these data to meet our criteria. We considered ‘bachelor degrees’ data for UK universities at the CAH level 3 grouping level with non-zero programme enrollment in the 2021/2022 academic year (most recently available).

HESA lists student enrolments by discipline across 244 universities. For Biomedical sciences, we removed several subject areas from the HESA list, including: Nursing and midwifery, Complementary and alternative medicines, counselling, psychotherapy and occupational therapy; we also added the subject area, “Medical Sciences”. This yielded a list of 116 universities.

For Biological sciences, we removed the subject areas Hair and beauty sciences, and Sport and exercise science from the list. This yielded a list of 110 universities.

A separate list of universities offering Biological Sciences/Biomedical Sciences was sourced from by-subject university rankings published by the Complete University Guide (2023). The university rankings offer a less comprehensive but more up-to-date list of universities offering that subject. As such, they were used to highlight universities which had been missed in the HESA data. Based on this information, two universities were added to the list of eligible universities offering degrees in the biomedical sciences and none were added to the biological sciences list of eligible universities, bringing the total up to 118 universities.

### 6.2 Determining participants to contact

We used the information published on University websites to determine the best participants to contact. We started by looking for the module leads for core data analysis and study design modules. Where multiple modules were taught, we chose the one with the most relevant teaching, prioritising more advanced ones (e.g. *Research Methods 2* over *Research Methods 1*), on the basis that module leads for more advanced modules are likely to have knowledge of what is taught in less advanced modules. We sometimes prioritised data analysis modules over research methods modules, as the survey requires detailed knowledge of data analysis teaching content. Where several modules were available, we sometimes contacted relevant staff (the programme lead, course lead or lecturers) to get an overview of course content. If we could not find contacts for relevant staff on the web pages, we used the departmental staff list to choose staff members to contact. In some cases, we identified survey participants by sending enquiry emails that asked a staff member to recommend someone to complete the survey. While searching for participants, we sometimes identified two, equally qualified, staff members to complete the survey (e.g. two module co-leads). In these cases, we contacted one staff member at random, and then emailed the other staff member later in the study if we had not received a reply. Towards the end of the study, when it was clear that multiple responses to a survey by focal schools were rare (and easily avoided by cancelling survey links), we emailed both potential participants immediately.

For departments where we had sent an enquiry but had not received a reply, we found a second person to contact. This person either received a survey link or enquiry email, depending on whether they were eligible to complete the survey.

We contacted up to four life sciences disciplines (Biological Sciences, Biomedical Sciences, Psychology, and Medicine) at each university. To distinguish disciplines within a university, we use the word “department”. At one university, two subdisciplines of Psychology exist, each with distinct core statistics and study design teaching. These two subdisciplines are treated as separate departments. On the other hand, there are universities where biological and biomedical sciences share core study design and data analysis teaching. It would not make sense to contact both departments, as the responses should be identical. Therefore, at universities where teaching is shared across two disciplines, we expected one response that would reflect teaching across both departments. However, as noted (Methods and Results), we attributed the responses in such cases to the primary discipline listed.

Reminder emails were sent that had “REMINDER” in the subject heading and a line stating how many responses had been received from that discipline (e.g. “*So far, we have received responses from **31%** of eligible Psychology Departments. Your response will allow us to form a better picture of statistics teaching in the UK.*”). We first sent reminder emails to staff who had received a survey link but had not completed the survey and then to staff who had received an enquiry email and had not replied. The length of time between receiving an initial email and a reminder email varied substantially between participants (range 1 week to 3 months).

## 7. ACKNOWLEDGEMENTS

The authors thank Stefano Coretta and Jarrod Hadfield for helpful discussion regarding the analysis of our data, and Debra Griffiths for help designing the survey. We thank the many respondents for our survey, without whose help this study would not have been possible.

## 9. AUTHOR CONTRIBUTIONS

### Conceptualization

Kasia Banas, Nick Colegrave, Crispin Y. Jordan, Nicola Romanò, Melanie Stefan, Will P. Kay

### Data Curation

Franziska McManus

### Formal Analysis

Crispin Y. Jordan, Will P. Kay, Franziska McManus, Nicola Romanò, Melanie Stefan

### Funding Acquisition

Kasia Banas, Nick Colegrave, Crispin Y. Jordan, Will P. Kay, Nicola Romanò, Melanie Stefan

### Investigation

Kait Clark, William P. Kay, Zografo Gina Koutsopoulou, Franziska McManus, Charlotte R. Pennington, Jenny Terry

### Methodology

Kasia Banas, Nick Colegrave, Katie A. Gilligan-Lee, Crispin Y. Jordan, Will P. Kay, Franziska McManus, Nicola Romanò, Melanie Stefan

### Project Administration

Crispin Y. Jordan, Franziska McManus, Nicola Romanò

### Resources

Hannah Cornish

### Supervision

Crispin Y. Jordan, Nicola Romanò

### Validation

Nicola Romanò

### Visualization

Crispin Y. Jordan, Franziska McManus, Nicola Romanò

### Writing - original draft and preparation

Nick Colegrave, Crispin Y. Jordan, Franziska McManus, Nicola Romanò

### Writing - review and editing

Vanessa Armstrong, Kasia Banas, Kait Clark, Katie A. Gilligan-Lee, Crispin Y. Jordan, William P. Kay, Zografo Gina Koutsopoulou, Franziska McManus, Charlotte R. Pennington, Melanie Stefan, Jenny Terry, Nicola Romanò

