## Supplemental Results for "Teaching reproducibility: a UK-wide comparison of undergraduate teaching in quantitative study design and analysis across four life science disciplines"

### SUPPLEMENTARY RESULTS

Supplementary Table 1: Models with Bernoulli response (‘what’ is taught) flagged by prior sensitivity analysis (using the method of Betancourt 2018).

| Topic | Figure | Analysis |
| --- | --- | --- |
| Study Design | Figure 7 | Observational vs. experimental approaches |
| Study Design | Figure 7 | Matching statistical methods to study design and to the scientific question / hypothesis |
| Study Design | Figure 7 | Need for replication in a study |
| Study Design | Figure 7 | Identifying or avoiding confounding variables |
| Study Design | Figure 7 | Blinding |
| Study Design | Figure 7 | Use of randomization throughout an experiment |
| Statistical Tests | Figure 9 | t-tests |
| Statistical Tests | Figure 9 | Correlation |
| Statistical Tests | Figure 9 | Simple linear regression |
| Statistical Tests | Figure 9 | ANOVA |
| Statistical Tests | Figure 9 | Path analysis |
| Statistical Tests | Figure 9 | Structural Equation modelling (SEM) |
| Statistical Tests | Figure 9 | Deep learning |
| Statistical concepts | Figure 6 | Descriptive statistics (Run with R 4.5.0) |
| Statistical concepts | Figure 6 | Estimating with uncertainty (understanding standard error and confidence intervals) |
| Interpreting Results | Figure 10 | Interpreting results in relation to p-values (Run with R 4.5.0) |
| Interpreting Results | Figure 10 | Interpreting results in relation to effect size with confidence intervals |
| Data handling | Figure 8 | Visualizing data |
